# Single-molecule visualization of transcription-replication conflicts reveals multiple orientation-dependent stalling and recovery pathways

**DOI:** 10.64898/2026.12.16.774517

**Authors:** Fritz Nagae, Masateru Takahashi, Lional T. Rajappa, Samir M. Hamdan, Karl E. Duderstadt

## Abstract

During DNA replication, replisomes encounter RNA polymerases (RNAPs) in either head-on (HO) or co-directional (CD) orientations, potentially triggering orientation-dependent cellular responses and genome instability. However, the dynamics of the replisome and RNAP during transcription-replication conflicts (TRC) having different orientations remains unknown. Here, we established a single-molecule fluorescence imaging platform to visualize reconstituted TRCs using T7 bacteriophage proteins. This allowed us to directly observe replisome stalling during head-on conflicts, and modulation of the replisome synthesis rate followed by RNAP eviction during co-directional encounters. Unexpectedly, in rare cases, we also observed recovery of replication and transcription during which replisomes and RNAPs bypassed or pushed each other. Molecular dynamics simulations reveal possible mechanisms supporting the RNAP recycling and bypassing pathways. Our findings provide a molecular basis for understanding TRC outcomes and their potential consequences for cellular responses.

## Introduction

DNA replication is essential for the faithful transmission of genetic information to daughter cells (O’Donnell et al., 2013). Because transcription also occurs on the same DNA template during DNA replication, replisomes inevitably encounter RNA polymerases (RNAPs) (Goehring et al., 2023; Gómez-González and Aguilera, 2019; Hamperl and Cimprich, 2016). Transcription–replication conflicts (TRCs) can impede replication fork progression, leading to the accumulation of single-stranded DNA (ssDNA) and DNA strand breaks (Goehring et al., 2023; Gómez-González and Aguilera, 2019; Hamperl and Cimprich, 2016). These aberrant DNA structures activate cellular pathways that repair DNA damage, resolve TRCs, and restart stalled replication forks, thereby ensuring the completion of genome duplication (Goehring et al., 2023; Gómez-González and Aguilera, 2019; Hamperl and Cimprich, 2016).

TRCs can occur in either a co-directional (CD) or a head-on (HO) orientation (Goehring et al., 2023; Gómez-González and Aguilera, 2019; Hamperl and Cimprich, 2016). In CD conflicts, the replisome encounters the rear of an RNAP moving in the same direction, whereas in HO conflicts, the replisome and RNAP move toward each other. Across bacterial and eukaryotic systems, HO conflicts are more detrimental to genome integrity than CD conflicts (Srivatsan et al., 2010; Mirkin and Mirkin, 2005; Prado and Aguilera, 2005). Moreover, it has been shown for eukaryotes that HO and CD conflicts elicit distinct cellular responses (Hamperl et al., 2017). These differences are likely to reflect the orientation-dependent physical interactions between the replisome and RNAP during TRCs. However, how the dynamics of the transcription and replication machineries are modulated by conflict orientation remains poorly understood. Consequently, molecular mechanisms underlying the orientation-dependent effects of TRCs on replication and transcription have not been available.

Although previous studies have revealed how TRCs impact the progression of transcription and replication (Srivatsan et al., 2010; Mirkin and Mirkin, 2005; Prado and Aguilera, 2005; Hamperl et al., 2017; Kumar et al., 2021; Liu and Alberts, 1995; Pomerantz and O’Donnell, 2010; Stoy et al., 2023), the effects of TRCs on the mechanics of individual molecular machineries have been elusive. Genome-wide sequencing and live cell imaging studies have revealed that replication forks stall or slow-down within transcribed genes, and DNA replication can repress transcription (Rojas et al., 2024; Tsirkas et al., 2022). Other studies have demonstrated that replisomes resume DNA synthesis immediately following conflicts and RNAPs rapidly resume transcription on nascent DNA consistent with the possibility that the two machineries may be able to bypass each other (Bruno et al., 2024; Fenstermaker et al., 2023). Collectively, these approaches have identified diverse outcomes of replication and transcription following TRCs. However, because ensemble measurements average across molecular populations and these assays lack sufficient spatial and temporal resolution, the distinct outcomes of individual molecular machineries during HO- and CD-conflicts have not been directly visualized. Real-time single-molecule imaging with high spatial and temporal resolution is therefore needed to elucidate the dynamics of individual machineries during TRCs.

In the cellular environment, numerous factors that independently influence transcription and replication co-exist and may complicate analysis on TRCs. In bacteria, nucleoid-associated proteins (NAPs) bind DNA non-specifically, organize the chromosome, and modulate both transcription and replication (Boudreau et al., 2018; Hao et al., 2014; Mazzuoli et al., 2025). In eukaryotes, chromosomal DNA is packed into nucleosomes composed of histone proteins, which can work as physical barriers to transcription and replication (Kireeva et al., 2002; Kurat et al., 2017; Studitsky, 1997). Furthermore, transcription and translation are coupled in bacteria because RNAPs and ribosomes can operate simultaneously on the same nascent transcript. Indeed, a recent study has suggested that transcription-translation coupling contributes to unscheduled TRCs (Cooke et al., 2025). These indirect and organism-specific factors complicate the interpretation of direct interactions between replisomes and RNAPs. Therefore, in vitro reconstitution systems containing only the transcription and replication machineries are required for isolating TRCs from these confounding factors and dissecting the reciprocal effects of transcription and replication. However, both reconstitution of eukaryotic transcription and DNA replication remains technically challenging because both processes involve dozens of protein components, unique biochemical conditions and complex regulatory interactions (Yeeles et al., 2015; Roeder, 2019; Nagae et al., 2026). These complexities make it difficult to establish a robust, well-controlled system for directly dissecting TRCs at the single-molecule level.

In this study, we developed single-molecule total internal reflection fluorescence (smTIRF) microscopy assays to directly visualize molecular events during TRCs. We reconstituted the bacteriophage T7 replisome and T7 RNAP, which together provide a tractable model system (Scherr et al., 2022; Retzer et al., 2026), and synchronized transcription and replication to visualize HO- and CD-conflicts in real time. We classified molecular trajectories according to the fates of the replisome and RNAP following each conflict and quantified the molecular properties associated with each outcome. HO-conflicts disrupted both replication and transcription, causing replisome stalling and either RNAP stalling or eviction. In contrast, CD-conflicts had less severe effects on replication fork progression but often compromised transcription through RNAP eviction. A small fraction of events revealed additional outcomes, including the replisome and RNAP pushing against each other during HO-conflicts, RNAP bypassing the replisome onto the lagging strand during HO-conflicts, and replisome bypassing RNAP during CD-conflicts. These rare events suggest alternative pathways for coordinating transcription and replication. We further performed coarse-grained molecular dynamics simulations of interactions between the helicase of the replisome, and RNAP to determine possible molecular mechanisms underlying RNAP and replisome bypassing. Together, our findings provide fundamental insights into the molecular pathways triggered by TRCs and mechanisms by which conflict orientation influences replication and transcription, with implications for the maintenance of genome integrity.

## Results

### Direct visualization of molecular outcomes upon transcription-replication conflicts

We developed a single-molecule fluorescent imaging pipeline to visualize head-on and co-directional conflicts between individual transcription and replication machineries using a total internal reflection fluorescence microscope (Fig.1A & B). Transcription-Replication Conflicts were reconstituted using purified T7 RNAP and T7 replisome (gp2.5/gp4/gp5/trx) proteins. First, we immobilized 28 kilo base-pair (kb) DNA molecules on the surface of a functionalized coverslip via biotin-streptavidin interactions. A Y-forked DNA handle, which has a single biotin at 5’-end of the leading strand, was ligated on one end of the DNA molecule. On the opposite end, a double-stranded DNA (dsDNA) handle with a single biotin on the 5’-end was introduced. For HO-conflicts, a T7 promoter sequence was positioned 3 kb away from the dsDNA handle oriented towards the Y-forked handle (Fig.1A). For CD-conflicts, the backbone sequence was flipped to position a T7 promoter 3 kb away from the Y-forked handle oriented towards the dsDNA handle (Fig.1B). Fluorescently labeled RNAP-LD655 was loaded onto the promoter in the presence of deoxyribonucleoside triphosphates (dNTPs) and ribonucleoside triphosphates (NTPs) except with uridine triphosphate (UTP) omitted. Subsequently, purified replication proteins gp2.5 (single-stranded DNA binding protein), gp4 (helicase-primase protein), and gp5/trx (DNA polymerase and co-factor) with dNTPs were introduced and the full complement of NTPs to synchronize transcription and replication reactions. Replication fork progression was visualized by staining DNA with SYTOX Orange and monitoring accumulation of the lagging strand product which forms a diffraction-limited spot that moves with the replisome (Supplementary Fig. 1A). Supplementing with NTPs after loading RNAP-LD655 in the UTP-omitted condition successfully initiated transcription (Supplementary Fig. 1B).

**Figure 1.**
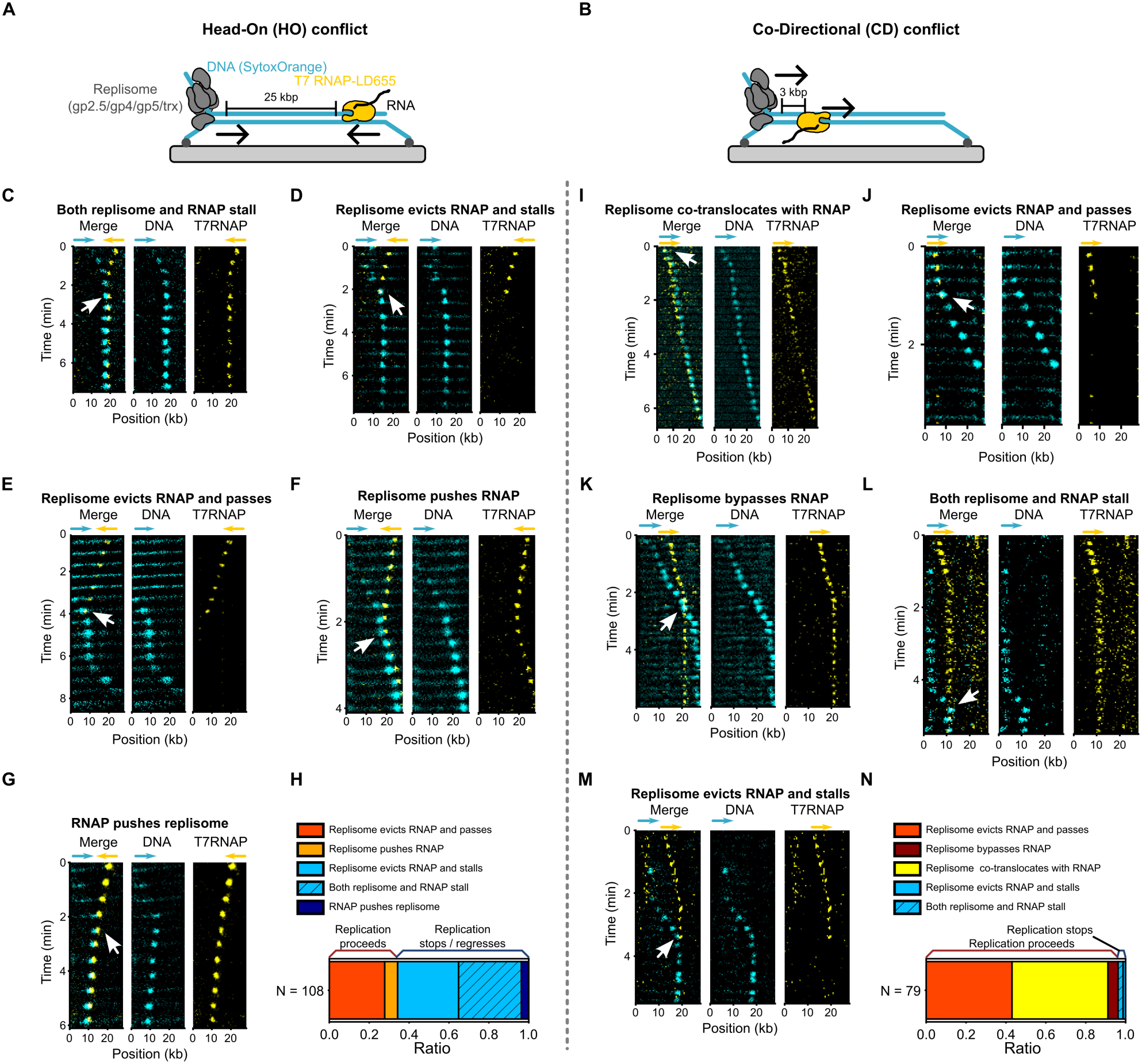
Single-molecule TIRF (smTIRF) microscope assays to visualize transcription-replication conflicts (TRC) in an HO- or CD-orientation. (**A & B**) Schematic of the TRC reactions on the DNA substrate for HO- (A) and CD-conflict (B). (**C** to **G**) Representative montages of HO-conflict between replisome and RNAP: (C) Both replisome and RNAP stall; (D) Replisome evicts RNAP and stalls; (E) Replisome evicts RNAP and passes; (F) Replisome pushes RNAP; (G) RNAP pushes replisome. A white arrow depicts a moment of the conflict. (H) Classification of molecular outcomes on HO-conflict. (**I** to **M**) Representative montages of CD-conflict between a replication fork and RNAP: (I) Replisome co-translocates with RNAP; (J) Replisome evicts RNAP and passes; (K) Replisome bypasses RNAP; (L) Both replisome and RNAP stall; (M) Replisome evicts RNAP and stalls. A white arrow depicts a moment of the conflict. (N) Classification of molecular outcomes on CD-conflict.

We observed HO-conflicts between RNAP and the replisome, and classified events into five outcomes based on the fate of each machinery after the encounters (Fig. 1C to G): (1) Both the replisome and RNAP stalling [Fig. 1C, 1H, Supplementary Fig. 1C & Supplementary Movie 1A; 31% (34/108)]; (2) the replisome evicting RNAP and stalling [Fig. 1D, 1H, Supplementary Fig. 1C & Supplementary Movie 1B; 31% (33/108)]; (3) replisome passage by eviction of RNAP [Fig. 1E, 1H, Supplementary Fig. 1C & Supplementary Movie 1C; 28% (30/108)]; (4) replisome pushing RNAP [Fig. 1F, 1H, Supplementary Fig. 1C & Supplementary Movie 1D; 6% (7/108)]; (5) RNAP pushing the replisome [Fig. 1G, 1H, Supplementary Fig. 1C & Supplementary Movie 1E; 4% (4/108)]. In 66% of HO-conflicts RNAP compromised replication fork progression leading to fork-stalling or fork-backtracking. In 96% of HO-conflicts replication forks compromised transcription leading to RNAP-stalling, RNAP-eviction or RNAP-backtracking. To exclude the possibility that the loss of LD655 signal was due to photobleaching of the dye instead of eviction, we determined the photobleaching kinetics of the dye alone the lifetime of which was 5*×* longer (Supplementary Fig. 2) than the mean of 13 *±* 9 frames observed prior to eviction.

We observed CD-conflicts between RNAP and the replisome, and classified events into five outcomes (Fig. 1I to M): (1) the replisome co-translocating with RNAP [Fig. 1I, 1N, Supplementary Fig. 3 & Supplementary Movie 2A; 48% (38/79)]; (2) the replisome passage by eviction of RNAP [Fig. 1J, 1N, Supplementary Fig. 3 & Supplementary Movie 2B; 43% (34/79)]; (3) The replisome bypassing a stalled RNAP [Fig. 1K, 1N, Supplementary Fig. 3 & Supplementary Movie 2C; 5% (4/79)]; (4) Both the replisome and RNAP stalling [Fig. 1L, 1N, Supplementary Fig. 3 & Supplementary Movie 2D; 3% (2/79)]; (5) The replisome evicting RNAP and stalling [Fig. 1M, 1N & Supplementary Movie 2E; 1% (1/79)]. In contrast to HO-conflicts, stalling of replication fork progression by a CD-colliding RNAP was a minor population. Furthermore, the replisome-bypassing RNAP event was observed only on CD-conflicts, but not on HO-conflicts. Visual inspection of the bypassing montages revealed that dsDNA region appeared behind the replisome, indicating continuous synthesis of the leading strand after the bypass. Together, our single-molecule imaging assays for TRC successfully visualized orientation-dependent outcomes of individual machineries.

### HO-conflicts limit the progression of replication and transcription

As shown in Fig. 1 and Fig. 2A, HO-conflicts limited both the progression of replication and transcription. To quantify to what extent HO-conflicts limit replisome and RNAP progression, we analyzed individual molecules and computed endpoint distributions along DNA. In the absence of RNAP, 66% of replisomes progressed to the end of the DNA substrate (Fig. 2B). The HO-colliding RNAP reduced the completion of replication to 17%, with synthesis mostly stopping at sites 10–20 kb from the starting site (Fig. 2B). Similarly, in the absence of a replisome, 59% of RNAPs completed transcription while HO-conflicts reduced completion to 3 %, and transcription stopped at sites 10–20 kb away from the Y-forked end (Fig. 2C). These results reveal that HO-conflicts interrupt both transcription and replication.

**Figure 2.**
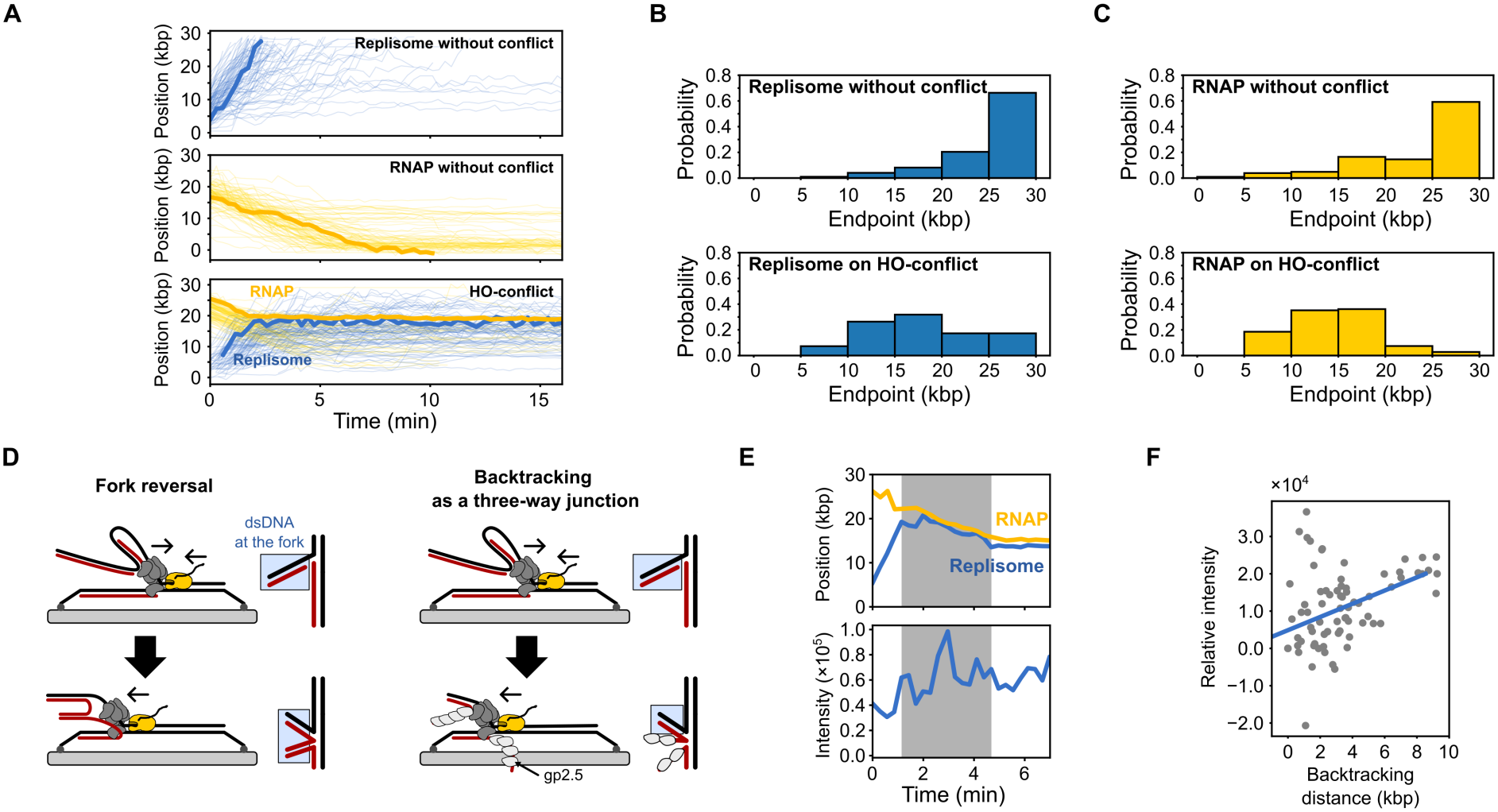
Analysis on smTIRF trajectories of HO-conflict between a replisome and RNAP. (**A**) Representative traces of positions of the replisome without conflict (top), RNAP without conflict (middle), and the replisome and RNAP on HO-conflict (bottom). Opaque blue and yellow lines indicate one representative trajectory of the replisome and RNAP, respectively. Translucent blue and yellow lines indicate all others. (**B**) Distribution of positions at end-point of replication without conflict (top) and on HO-conflict (bottom). (**C**) Distribution of positions at end-point of transcription without conflict (top) and on HO-conflict (bottom). (**D**) Schematics of a replication fork reversal by RNAP (left) and a replication fork backtracking with maintaining a three-way junction (right). Blue rectangles indicate dsDNA regions at a fork junction, which should appear as a DNA blob in the smTIRF assays. (**E**) Representative traces of positions of the replisome and RNAP on HO-conflict (top) and intensities of a DNA blob at a fork junction (bottom). Blue and yellow lines indicate the trace of the replisome and RNAP, respectively. The areas shaded in gray indicate when backtracking is occurring. (**F**) The correlation plots between distances where the replisome was backtracked and intensities of a DNA blob at a fork junction. The intensities were subtracted by those at the moment of the conflict. Each gray dot represents one frame in four individual trajectories showing replication fork backtracking. Blue line represents fitting by linear regression.

As the replisome and RNAP progress and unwind dsDNA, positive torsional stress on DNA could potentially accumulate ahead of the active molecular machineries (Retzer et al., 2026; Jia et al., 2025; Liu and Wang, 1987; Qian et al., 2026). Although rotation of the DNA along a helical axis was not constrained at the ends, transient accumulation of the torsional stress between the machineries could possibly modulate their progression. To check the long-range interactions between HO-colliding molecules, we performed kinetics change-point (KCP) analysis (Hill et al., 2018) to compute burst rates of transcription or replication along DNA in the absence and presence of the conflict. The mean velocity of the replisome and RNAP before the HO-conflict was 117 *±* 68 nt/sec and 48 *±* 11 nt/sec, which are comparable to the rates for each machine alone (122 *±* 62 and 42 *±* 12 nt/sec, respectively) (Supplementary Fig. 4A to C) and consistent with previous observations (Scherr et al., 2022; Retzer et al., 2026; Duderstadt et al., 2016). This indicates no influence from transient accumulation of the torsional stress upon transcription and replication, likely due to the allowed free rotation at the ends of the DNA.

Since unidirectional movement of the lagging strand product is coupled with unwinding of parental dsDNA, backward movement of the products corresponds to re-zipping of the parental DNA templates. This indicates that the fork backtracking requires unwinding of both synthesized dsDNA strands and re-annealing of the parental template (Fig. 2D). If the unwound synthesized leading and lagging ssDNA are also re-annealed, a three-way forked junction is converted to four-way junction, resulting in fork reversal (Fig. 2D, left). Alternatively, the ssDNA-binding protein, gp2.5 can protect exposed ssDNA regions to preserve the three-way junction (Fig. 2D, right). These two outcomes would be expected to result in different changes in the amount of dsDNA remaining at the replication fork. In the case of fork reversal, we would predict no change in the amount of dsDNA at the junction whereas we would predict that protection of ssDNA by gp2.5 during backtracking would gradually decrease the amount of dsDNA (Fig. 2D). To distinguish between these possible outcomes, we integrated the dsDNA intensity at the junction. We did not observe a drop during backtracking (Fig. 2E & 2F), suggesting that HO-conflicts induce replication fork reversal.

### The replisome tolerates CD-conflicts at the expense of transcription

A major outcome of CD-conflicts was co-translocation of the replisome and RNAP (Fig. 1N). Some co-translocation events showed that transcription and replication were completed to the end while others showed eviction of RNAP in the middle (Fig. 3A). To determine how CD-conflicts affect the progression of the replisome and RNAP, we analyzed CD-colliding molecules and computed their end-point distributions. In the presence of CD-colliding RNAP, 49% of replisomes completed replication to the end (Fig. 3B) compared with 66% in the absence of RNAP (Fig. 2B) consistent with less severely restricted replication fork progression than during HO-conflicts. On the other hand, CD-colliding replisomes reduced the completion of transcription to 8%, and transcription stopped at sites 10–20 kb away from the T7 promoter (Fig. 3B). Moreover, the end-point analysis only on the co-translocating events, which are the most frequent outcome during CD-conflicts, also revealed that only 15% of molecules completed transcription (Supplementary Fig. 5A). On average, RNAPs that co-translocated with the replisome were evicted 3 *±* 0.01 minutes after starting. We could exclude the possibility that these events resulted from photobleaching of the LD655 dye attached to RNAP prior to completion of transcription by determining that the dye lifetime under the experimental imaging conditions (22.4 *±* 0.01 minutes) (Fig. 3C) was 7*×* longer than the eviction time. Together with our observation that the second most frequent outcome is eviction of RNAP when the replisome first reaches RNAP (Fig. 1D), these results suggest that CD-conflicts with the replication fork primarily interrupt transcription by RNAP eviction.

**Figure 3.**
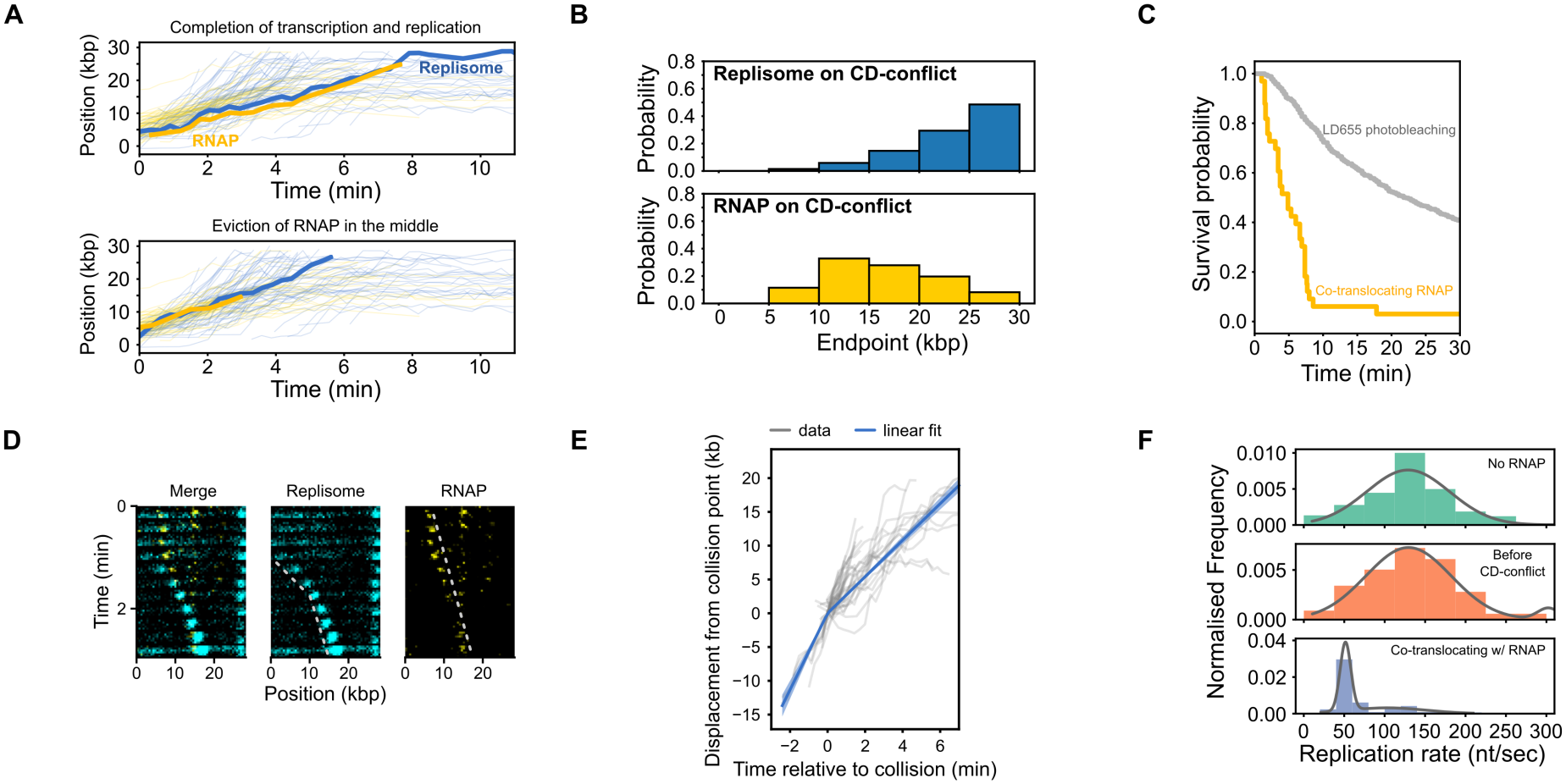
Analysis on smTIRF trajectories of CD-conflict between a replisome and RNAP. (**A**) Two representative traces of positions of the replisome and RNAP on CD-conflict. Both replication and transcription were completed to the end in the top panel while the bottom panel showed eviction of RNAP in the middle. Opaque blue and yellow lines indicate one representative trajectory of the replisome and RNAP, respectively. Translucent blue and yellow lines indicate all others. (**B**) Distribution of positions at end-point of replication (top) and transcription (bottom) on CD-conflict. (**C**) The survival probability plot of LD655 signal immobilized on surface (gray) and RNAP-LD655 co-translocating with the replisome (yellow). (**D**) A representative montage where the replisome slowed down after CD-conflict and during co-translocation with RNAP. Gray dot lines represent a shift of velocity of the replisome and RNAP before and after the conflict. (**E**) Time-displacement traces of the replisome co-translocating events aligned at the time of the collision. The traces before and after CD-conflict were fit separately using linear regression (94 *±* 4 and 45 *±* 1 nt/sec, respectively; mean *±* standard error of the mean). Blue line and shaded area indicate the fitting line and the 99% pointwise confidence bands while gray lines indicate all the traces. (**F**) Distribution of the replisome velocity without conflict (top, green; N = 124), before CD-conflict with RNAP (middle, orange; N = 68), and during co-translocation with RNAP (bottom, blue; N = 38), weighted by the length along which the replisome moved. The maximum likelihood fitting was used to fit the distribution with the sum of two Gaussian functions.

We identified a subpopulation of events where the rate of the replication fork shifted during co-translocation with RNAP (Fig. 3D & Supplementary Fig. 5B). Alignment of individual traces at the time of the conflict revealed an obvious shift of the replication fork velocity during co-translocation with RNAP (Fig. 3E). To precisely examine how co-translocating RNAP modulates the kinetics of replication fork progression, we computed burst rates of replication during co-translocation with RNAP. Prior to the conflict, the mean replication rate was 128 *±* 67 nt/sec, comparable to the rate in the absence of RNAP (Fig. 3F). When replication forks co-translocated with RNAP, the mean rate was significantly reduced to 52 *±* 7 nt/s, a rate comparable to that of RNAP alone (Fig. 3F & Supplementary Fig. 4B). Together, these findings suggest that a CD-colliding RNAP slows down replication fork progression to the transcription rate until passage by eviction.

### RNAP can remain on DNA as a ternary complex with RNA after HO- or CD-conflicts

To our surprise, TRC experiments demonstrated that RNAP can remain at replication forks when the polymerase stalls or backtracks during HO-conflicts or during CD co-translocation. However, the molecular consequences of the conflicts on the integrity of the RNAP ternary complex remained unclear from these observations alone. Therefore, we introduced 10 nM SYTO RNASelect into the reaction buffer to visualize RNA products in real-time. To avoid excitation and emission spectrum overlap with SYTO RNASelect, we generated LD655 labeled DNA polymerases (gp5) and RNAP-LD555 to allow for simultaneous three-color imaging of replication and transcription progression (Fig. 4A & 4B). To prevent photo-sensitive cleavage of RNA and disruption of transcription, we used much lower concentration of SYTO RNASelect than that in a previous study (250 nM) (Chong et al., 2014), increasing a signal-to-noise ratio and disabling to detect fluorescence increase with RNAP progression (Supplementary Fig. 6A). Nevertheless, in the absence of SYTO RNASelect, we did not observe any RNA signal, ruling out the possibility of a crosstalk of LD555 fluorophore (Supplementary Fig. 6B). Our single-molecule assay using this labeling scheme revealed DNA polymerase movement with the lagging strand product, and RNA co-localization with RNAP, indicating active replication and transcription (Supplementary Fig. 6A to C). Therefore, the three-color labeling scheme allowed for simultaneous visualization of replisome and RNAP movement, in addition to RNA production.

**Figure 4.**
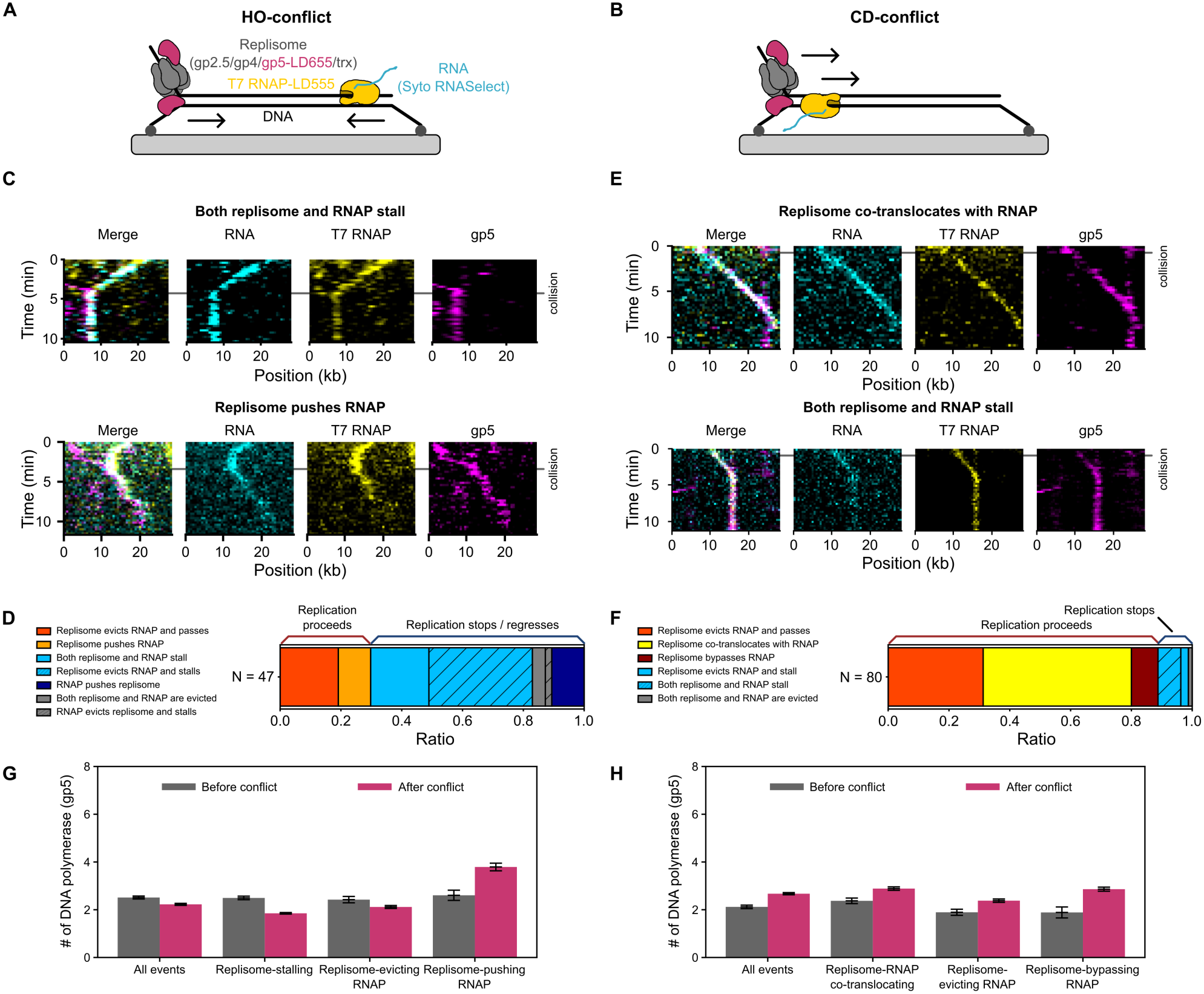
The smTIRF microscope assays with three-color labelling scheme to visualize fates of RNA during HO- or CD-conflict. (**A & B**) Schematic of the TRC reactions on the DNA substrate for HO- (A) and CD-conflict (B). (**C**) Representative kymographs of HO-conflict between the replisome and RNAP. (**D**) Classification of molecular outcomes on HO-conflict. (**E**) Representative kymographs of CD-conflict between the replisome and RNAP. (**F**) Classification of molecular outcomes on CD-conflict. (**G & H**) Comparison of the number of gp5 DNA polymerase at a replication fork before and after HO- (G) or CD-conflict (H). Error bars represent mean *±* SEM. The 99% confidence intervals of the gp5 number before and after HO-conflict are [2.35, 2.67] and [2.12, 2.34] in all the events, [2.30, 2.69] and [1.77, 1.93] in replisome-stalling events, [2.08, 2.77] and [1.96, 2.28] in replisome-evicting-RNAP events, and [2.05, 3.16] and [3.38, 4.20] in replisome-pushing-RNAP events. The 99% CIs of the gp5 number before and after CD-conflict are [1.93, 2.31] and [2.55, 2.79] in all the events, [2.07, 2.67] and [2.70, 3.07] in replisome-RNAP-co-translocating events, [1.56, 2.22] and [2.20, 2.56] in replisome-evicting-RNAP events, and [1.29, 2.48] and [2.64, 3.08] in replisome-bypassing-RNAP events.

Next, we imaged HO- and CD-conflicts using the three-color labeling scheme (Fig. 4C to F, Supplementary Fig. 7A & B). Interestingly, in addition to the outcomes from the previous two-color experiments, we observed two types of additional outcomes: RNAP stalling and eviction of the replisome; Eviction of both the replisome and RNAP (Supplementary Fig. 7A & B). The outcomes of replisome eviction were characterized by the complete disappearance of DNA polymerases at the replication fork. These were rare events with the overall populations of HO- and CD-conflict outcomes remaining unchanged in comparison to the two-color experiments (Fig. 1H, 1N, 4D, & 4F).

Visual inspection of kymographs revealed that RNA moved together with RNAP until an HO-conflicts with the replisome (Fig. 4C). During the HO-conflicts, 54% of molecules showed fork-stalling with RNAP-stalling or RNAP-eviction (Fig. 4D), consistent with the two-color single-molecule assays (62%; Fig. 1H). In 82% (14/17) of the polymerase-stalling trajectories, RNA remained colocalized with RNAP after the HO-conflict (Fig. 4C, top & Supplementary Fig. 7A), supporting maintenance of a ternary complex of RNAP with DNA and RNA at the collision site. Surprisingly, in all the fork-pushing trajectories, we observed RNA moving backwards together with RNAP (Fig. 4C, bottom & Supplementary Fig. 7A). These observations indicate that RNAP can remain intact as a ternary complex together with DNA and RNA even after a conflict with an actively progressing replisome.

For CD-conflicts, RNA moves together with RNAP similar to our observations for HO-conflicts (Fig. 4E & Supplementary Fig. 7B). After the CD-conflict, the replisome and RNAP co-translocated in 49% (39/80) of molecules, consistent with the two-color single-molecule assays (Fig. 4F). For the co-translocating molecules, RNA remained colocalized with RNAP, suggesting active transcription even in the presence of a trailing replisome (Fig. 4E, top & Supplementary Fig. 7B). Also, as observed during HO-conflicts, for molecules where RNAP-stalls, RNA also colocalizes with RNAP after the conflict (Fig. 4E, bottom & Supplementary Fig. 7B). These results indicate that for molecules where RNAP remains on the DNA after CD-conflicts, RNAP forms a ternary complex with DNA and RNA rather than non-specific binding of protein to DNA.

### Transcriptional obstacles do not induce accumulation of DNA polymerases

Previous studies revealed that each T7 replisome contains approximately 2–3 DNA polymerases during replication, with this number increasing significantly to 11 under conditions of torsional constraint when extra DNA polymerases are available (Retzer et al., 2026; Geertsema et al., 2014). To test if the replisome accumulates DNA polymerases when it encounters and overcomes a HO- or CD-oriented RNAP, we quantified the number of DNA polymerases by normalizing the LD655 fluorescence intensities integrated around the replisome by the mean intensity of a single DNA polymerase.

Before the HO-conflict, the number of DNA polymerases at the replication fork was 2.5 *±* 0.1 (Fig. 4G), consistent with previous observations. During replisome-evicting-RNAP and replisome-pushing-RNAP events where the replisome kept moving after the HO-conflict, we did not observe any obvious increase in DNA polymerase number (Fig. 4G & Supplementary Fig. 8A). Also, during replisome-stalling events, although we observed a slight increase during the moment of the conflict (2.7 *±* 0.2), the DNA polymerase number after the conflict (1.9 *±* 0.03) was once again comparable with that before (Fig. 4G & Supplementary

Fig. 8A). Because the DNA polymerase gp5 can persist on the lagging strand even if the helicase gp4 was displaced(Duderstadt et al., 2016), we cannot distinguish replisome disassembly by gp4 displacement from replisome stalling with gp4 bound. Despite the presence of gp4, unlike a torsional constraint, the HO-colliding RNAP did not induce DNA polymerase accumulation to support the replisome overcoming transcriptional obstacles.

As shown above, upon CD-conflicts, RNAP slowed down the replisome in co-translocating molecules (Fig. 3D to 3E), suggesting that the co-translocating RNAP can physically block replication progression. To examine if co-translocation with RNAP induces DNA polymerase accumulation, we compared the number of DNA polymerases before and after the CD-conflict for the co-translocating molecules. The estimated number of DNA polymerases before and after the CD-conflict was 2.4 *±* 0.1 and 2.9 *±* 0.1, respectively (Fig. 4H & Supplementary Fig. 8B), comparable with previous observations. In the replisome-evicting-RNAP and replisome-bypassing-RNAP events, the DNA polymerases number was also comparable before and after conflicts (Fig. 4H & Supplementary Fig. 8B). Together, these observations suggest that neither HO- nor CD-conflicts induce DNA polymerase accumulation at the replication fork to overcome the transcriptional obstacles.

### Transverse flow imaging of TRCs reveals recycling of RNAP to the lagging strand

During replisome stalling, replisome pushing, and replisome co-translocating events, the fluorescent signal of the replisome and RNAP are co-localized at the same location on the DNA (Fig. 1C, 1D, 1F, 1I & 1L). The lagging strand DNA is not attached to the surface, and in the absence of flow it forms a blob diffusing around the location of the replisome. Thus, the position of the replisome overlaps with a diffraction-limited spot containing the entire lagging strand product. Based on this experimental design, we proposed two possible mechanisms for colocalization of the replisome and RNAP. In one scenario, RNAP engages with the parental DNA, and the replisome stalls, pushes or co-translocates with RNAP (Fig. 5A). In the other scenario, RNAP bypasses the replisome and is recycled to the lagging strand together with RNA, and either stalls or continues transcription on the lagging strand (Fig. 5A).

**Figure 5.**
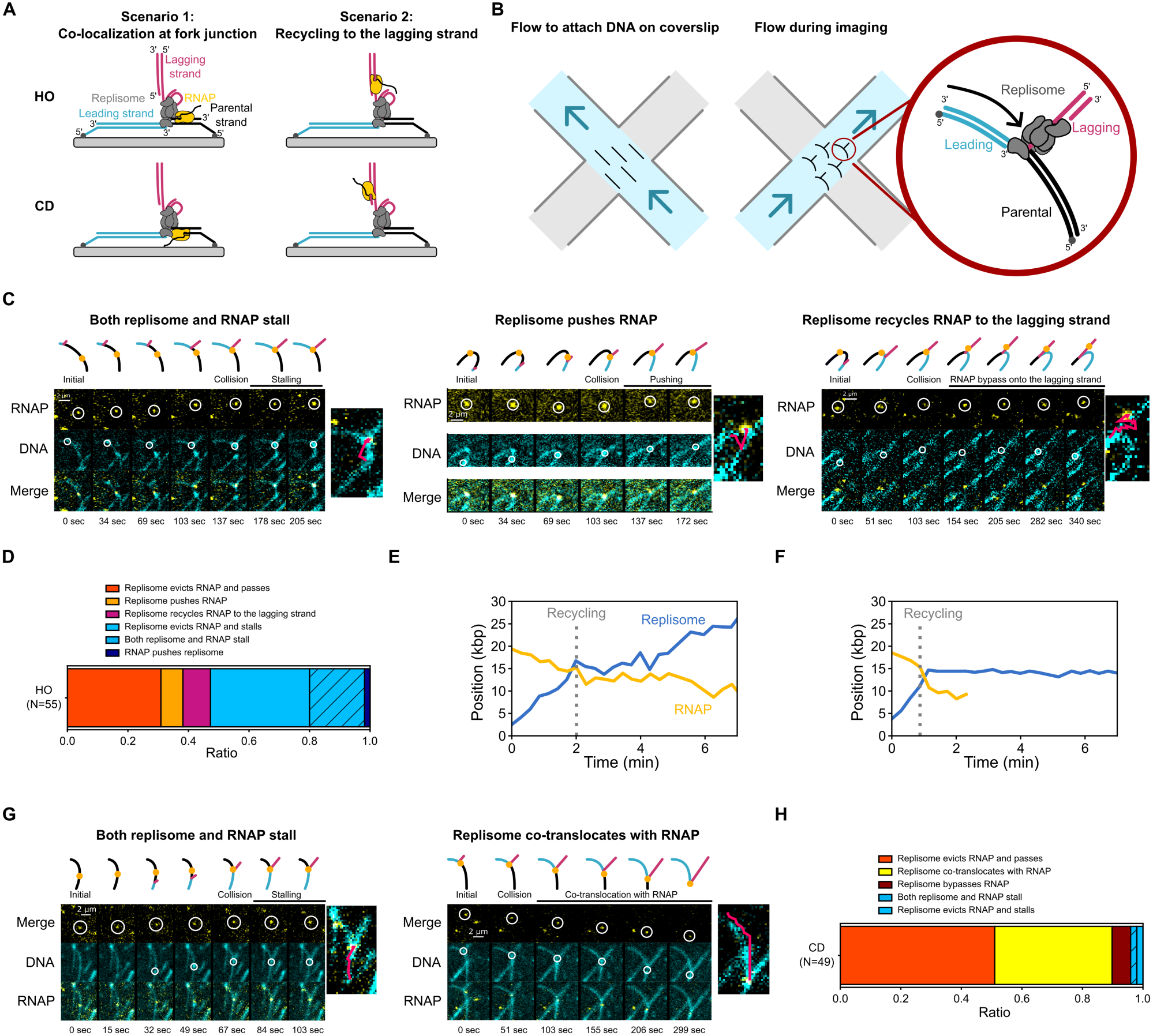
The smTIRF microscope assays under a transverse buffer flow to distinguish colocalization of RNAP at a replication fork from recycling of RNAP to the lagging strand. (**A**) Schematics of colocalization of RNAP at a replication fork (left) and recycling of RNAP to the lagging strand (right) on HO- (top) and CD-conflict (bottom). (**B**) Schematic of the smTIRF assays under a transverse buffer flow. After DNA substrates were immobilized onto a surface of coverslips with a buffer flow in a one direction, a buffer flow perpendicular to the attachment flow is used to extend the lagging strand during imaging. The extended DNA segment corresponds to the lagging strand (magenta) while the DNA segments from the end to start replication to a fork junction, and from the fork junction to the opposite end correspond to the leading (cyan) and parental strand (black), respectively. (**C**) Representative montages of the transverse smTIRF assays of HO-conflict between the replisome and RNAP. White open circles point out positions of RNAP on the DNA and replication fork junction. Right panels are magnified snapshots at the last frame of each event. Red polylines correspond to traces of RNAP. The ‘0 sec’ marks the initial frame of each event. (**D**) Classification of molecular outcomes on HO-conflict. (**E & F**) Representative traces of positions of the replisome and RNAP on HO-conflict. The position of RNAP before and after recycling corresponds to that on the parental and lagging strand, respectively. RNAP moved along with the lagging strand after recycling while the replisome kept to translocate (E) or stalled (F) after the recycling. (**G**) Representative montages of the transverse smTIRF assays of CD-conflict. White open circles point out positions of RNAP on the DNA and replication fork junction. Right panels are magnified snapshots at the last frame of each event. Red polylines correspond to traces of RNAP. The ‘0 sec’ marks the initial frame of each event. (**H**) Classification of molecular outcomes on CD-conflict.

To determine whether RNAP remains in front of the replisome or bypasses the replisome onto the lagging strand, we performed transverse flow imaging experiments in which a perpendicular flow was applied to extend and spatially resolve the lagging-strand product (Retzer et al., 2026) (Fig. 5B). For these experiments, we returned to the two-color labeling scheme using the SytoxOrange DNA stain and RNAP-LD655 to visualize DNA structure while tracking the position of RNAP. Spatial separation of the parental, leading, and lagging strands during DNA replication allowed us to distinguish between RNAPs that remained at the replication fork and those that were recycled to the lagging strand.

Prior to collisions between the replisome and RNAP, the lagging strand extended from the immobilized arch-shape DNA as expected (Fig. 5C & Supplementary Fig. 9A). During HO-conflicts, we observed replisome-stalling together with RNAP-stalling or RNAP-eviction in 51% (28/55) of events, and replisome pushing RNAP in 7% (4/55) of events, consistent with experiments performed without transverse flow (Fig. 5 C, 5 D, Supplementary Fig. 9A, Supplementary Movie 3A & B). In these events, RNAP co-localized at the replication fork junction during the HO-conflict, and stalled or backtracked, consistent with RNAP remaining bound to the parental strand in front of the replisome (Fig. 5C, Supplementary Fig. 9A, Supplementary Movie 3A & B). To our great surprise, in 9% (5/55) of events, we observed RNAP bypass the replisome onto the lagging strand (Fig. 5C, 5D, Supplementary Fig. 9A, Supplementary Movie 3C & D) consistent with RNAP recycling during HO-conflicts.

Further analysis revealed not only did RNAP bypass the replisome onto the lagging-strand, but it continued translocating. This unexpected observation revealed a pathway where RNAP can move along with the lagging strand after an HO-conflict with the replication fork (Fig. 5E & 5F). Moreover, we observed that the replisome can also continue to progress after the recycling in 40% (2/5) of the recycling events with the replisome stalling after the recycling in others (3/5) (Fig. 5E & 5F). These observations suggest that the recycling pathway contributes to both completion and failure of replication.

During CD-conflicts, we observed that RNAP stalled and co-translocated with the replication fork in 2% (1/49) and 39% (19/49) of events (Fig. 5G, 5H, Supplementary Fig. 9B, Supplementary Movie 4A & B), respectively. On the other hand, out of 49 observations of CD-conflicts, none displayed recycling of RNAP to the lagging strand. In total, five outcomes were observed, consistent with the experiments conducted in the absence of transverse flow (Fig. 1N & 5H). These results indicate that a CD-colliding RNAP co-localizes in front of the replisome and co-translocates with the replication fork, rather than bypassing the replisome by recycling to the lagging strand.

### Coarse-grained molecular dynamics simulations reproduce helicase translocation

To determine the mechanisms that support RNAP recycling and bypassing pathways, we next performed coarse-grained molecular dynamics (MD) simulations of HO- and CD-conflicts. Our single-molecule imaging experiments revealed orientation-dependent collision outcomes in which RNAP bypassed the replisome during HO-conflicts and the replisome bypassed RNAP during CD-conflicts (Fig. 1K & 5C). To gain deeper mechanistic insights into these events, we started by considering the structural organization of the replisome. At the leading edge of the replication fork, parental DNA is unwound by the helicase followed by the polymerases that perform DNA synthesis behind. Given this structural arrangement, we reasoned that during HO- and CD-conflicts, the helicase is the first replisome component that encounters RNAP. Therefore, we focused our simulations on collisions between the helicase and RNAP.

First, we built a coarse-grained model based on cryo-EM structures of bacteriophage T7 gp4 helicase to reproduce translocation along ssDNA and unwinding of dsDNA (Fig. 6A). For protein, we used the AICG2+ model (Li et al., 2014), where a single amino acid is represented as a bead placed at a position of the Cα atom. For DNA, we used the 3SPN.2 model (Hinckley et al., 2013), where a single nucleotide is represented as three beads of base, sugar, and phosphate groups. Potential energy functions for proteins stabilized the reference structure and captured conformational fluctuations while those for DNA stabilized the B-form DNA structure, persistent length of ss and dsDNA, melting temperature, and hybridization rate.

**Figure 6.**
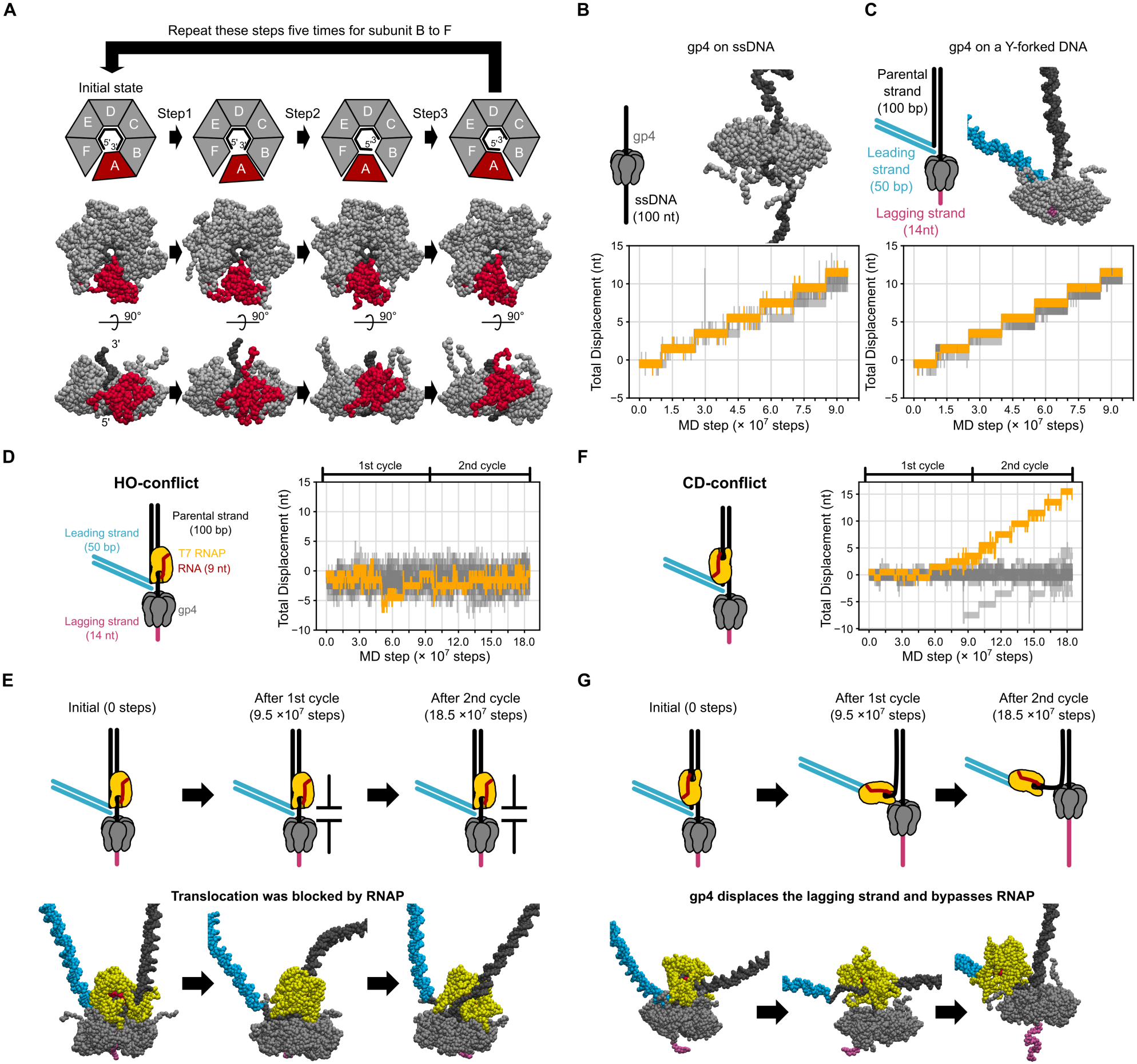
Coarse-grained molecular dynamics simulations of HO- or CD-conflict between gp4 and T7 RNAP. (**A**) Coarse-grained model and structures of gp4 bound to ssDNA during potential switching among three states in either of subunits. DNA is shown as black beads; gp4 as gray and red beads. (**B**) An initial structure of gp4 bound to 100-nt ssDNA (top) and time trajectories of gp4 displacement under the potential switching scheme (bottom). An orange line indicates one representative trajectory and gray lines indicate all others. (**C**) An initial structure of gp4 bound to a Y-fork DNA (top) and time trajectories of gp4 displacement under the potential switching scheme (bottom). An orange line indicates one representative trajectory and gray lines indicate all others. An inset indicates a final structure of gp4 with the Y-fork DNA after a single cycle of the potential switching. (**D**) A schematic of an HO-conflict between gp4 and RNAP (left) and time trajectories of gp4 displacement under the potential switching scheme (right). An orange line indicates one representative trajectory and gray lines indicate all others. (**E**) Schematics and structures of gp4 colliding with RNAP in an HO-orientation at an initial frame (left), after one cycle of potential switching (middle), and after two cycles (right). (**F**) A schematic of a CD-conflict between gp4 and RNAP (left) and time trajectories of gp4 displacement under the potential switching scheme (right). An orange line indicates one representative trajectory and gray lines indicate all others. (**G**) Schematics and structures of gp4 colliding with RNAP in a CD-orientation at an initial frame (left), after one cycle of potential switching (middle), and after two cycles (right).

A previous study identified three distinct conformations of gp4 that exhibit a gradual shift of one gp4 subunit from 5’- to 3’-end of ssDNA, and suggested a hand-over-hand mechanism of ssDNA translocation by a sequential conformational change of all six subunits (Gao et al., 2019). To mimic the dTTP-driven conformational change of gp4, we employed a potential-switching scheme, where energy functions stabilized 18 reference structures (3 states for each of the 6 subunits) were periodically switched (Fig. 6A). This potential-switching scheme could successfully reproduce the ssDNA translocation and dsDNA unwinding of the eukaryotic replicative helicase CMG in a previous study (Nagae et al., 2025).

We performed 10 individual runs of simulations of the helicase bound to 100 nt ssDNA under the conformational switching scheme. At each state transition, the conformation of gp4 was rapidly relaxed and reached equilibrium even after abrupt switching of the potential function (Supplementary Fig. 10A). After a single cycle of potential switching, gp4 translocated by 11 *±* 1 nucleotides in the 5’→3’direction (Fig. 6B & Supplementary Movie 5A). The previous cryo-EM study suggested that a complete translocation cycle involves helicase translocation over 12 nt in six steps because each single subunit binds 2 nt (Gao et al., 2019). Subsequently, to perform simulations of dsDNA unwinding by gp4, we engaged the gp4 translocation model with a Y-forked DNA substrate containing 100 bp and 50 bp of dsDNA for the parental and leading strands, along with 14 nt and 6 nt of ssDNA for the lagging and leading strands, respectively (Fig. 6C). After a single conformational switching cycle, gp4 translocated along the lagging strand ssDNA by 12 *±* 1 nt (Fig. 6C & Supplementary Movie 5B), and unwound dsDNA by 12 *±* 1 bps by excluding the leading strand from the central pore of the gp4 complex (Supplementary Fig. 10B). Together, our coarse-grained model of the gp4 helicase domains reproduced sequential translocation along ssDNA and unwinding of dsDNA.

### Simulations support helicase passage without RNAP eviction during CD-conflicts

To simulate RNAP colliding with translocating helicases in HO- or CD-orientations, we constructed a coarse-grained model of a DNA-RNA-RNAP ternary complex based on an available crystal structure (Yin and Steitz, 2004). For DNA and protein, we used the 3SPN.2 and AICG2+ models with their corresponding potential energy functions as described previously. For RNA, we used the Gō-like model (Hori and Takada, 2012), where a single nucleotide is represented as three beads of base, sugar, and phosphate groups. Parameters of the potential energy function for the RNA model were calibrated to stabilize the reference structure and to reproduce conformational fluctuations observed on all-atom MD simulations, incorporating the free energy difference specific to melting DNA-RNA hybrids (See details in Materials and Methods). We placed the DNA-RNA-RNAP ternary complex downstream of the helicase either co-directional or having the opposite direction of helicase translocation for simulations of CD- and HO-conflicts.

We performed 20 individual runs of the helicase translocation simulations with RNAP in the HO-orientation (Fig. 6D). After a single cycle of conformational switching of the helicase, the helicase translocated by −2 *±* 1 nt, all trajectories showed physical blocking of the helicase translocation by RNAP (Fig. 6D, 6E & Supplementary Movie 6A). Because the helicase translocates along the same strand used by RNAP as a template, the interactions between the template strand, RNA, and RNAP serve as a robust barrier against helicase translocation. Indeed, even after an additional round of the conformational switching, helicase translocation along the lagging strand ssDNA was blocked by RNAP (Fig. 6D & 6E). Moreover, we obtained no trajectories showing direct recycling of RNAP to the lagging strand without dismantling the ternary complex. The radius of the central pore of the gp4 helicase is 20 nm, much smaller than the hydrodynamic radius of T7 RNAP (42 nm) which is predicted using HullRad (Fleming et al., 2024), suggesting that a direct recycling of T7 RNAP by passing through the gp4 pore is sterically impossible.

We also performed 20 individual simulations of helicase translocation with RNAP in a CD-orientation (Fig. 6F). In 90% of trajectories (18/20), the RNAP stably formed a ternary complex with DNA and RNA, and the helicase translocated by 3 *±* 1 nt after two rounds of the helicase conformational switching (Supplementary Fig. 10C). These trajectories did not show the active translocation due to physically occluding the downstream ssDNA by RNAP, similarly to the HO-conflict (Supplementary Fig. 10C & D). However, in the remaining trajectories (2/20), the non-template strand in the transcriptional bubble was displaced from the DNA-RNA-RNAP ternary complex while the template strand remained engage by RNAP and RNA (Fig. 6F, 6G & Supplementary Movie 6B). Because the helicase engaged with the non-template strand of the CD-colliding RNAP complex, the displacement of the non-template strand from RNAP allowed the helicase to access the downstream ssDNA, and to bypass the RNAP complex. The number of contacts between the non-template strand and RNAP in the native structure was half those between the template strand and RNAP (Supplementary Fig. 10E & F). Moreover, an average potential energy between the non-template strand and RNAP during the simulations was −21 *±* 4 kcal/mol, larger than that between the template strand and RNAP (−59 *±* 3 kcal/mol) (Supplementary Fig. 10G). These indicate that the interactions with the non-template strand are more vulnerable to external forces than those with the template strand. These findings suggest a pathway allowing for helicase bypass without eviction of the full ternary complex.

### Simulations support helicase translocation past DNA-RNA hybrids without eviction

Because a typical time-scale of RNAP displacement (seconds) (Koh et al., 2018) is much longer than the time-scale of coarse-grained MD simulations (microseconds), our simulation did not fully reproduce the process of RNAP eviction. To further visualize dynamics of TRCs after RNAP eviction, we omitted RNAP from the simulation system, and repeated MD simulations. The 24-nt RNA stayed on the parental strand and formed a 9-bp DNA-RNA hybrid with either the non-template or template strands for the CD- and HO-orientations (Fig. 7A), respectively.

**Figure 7.**
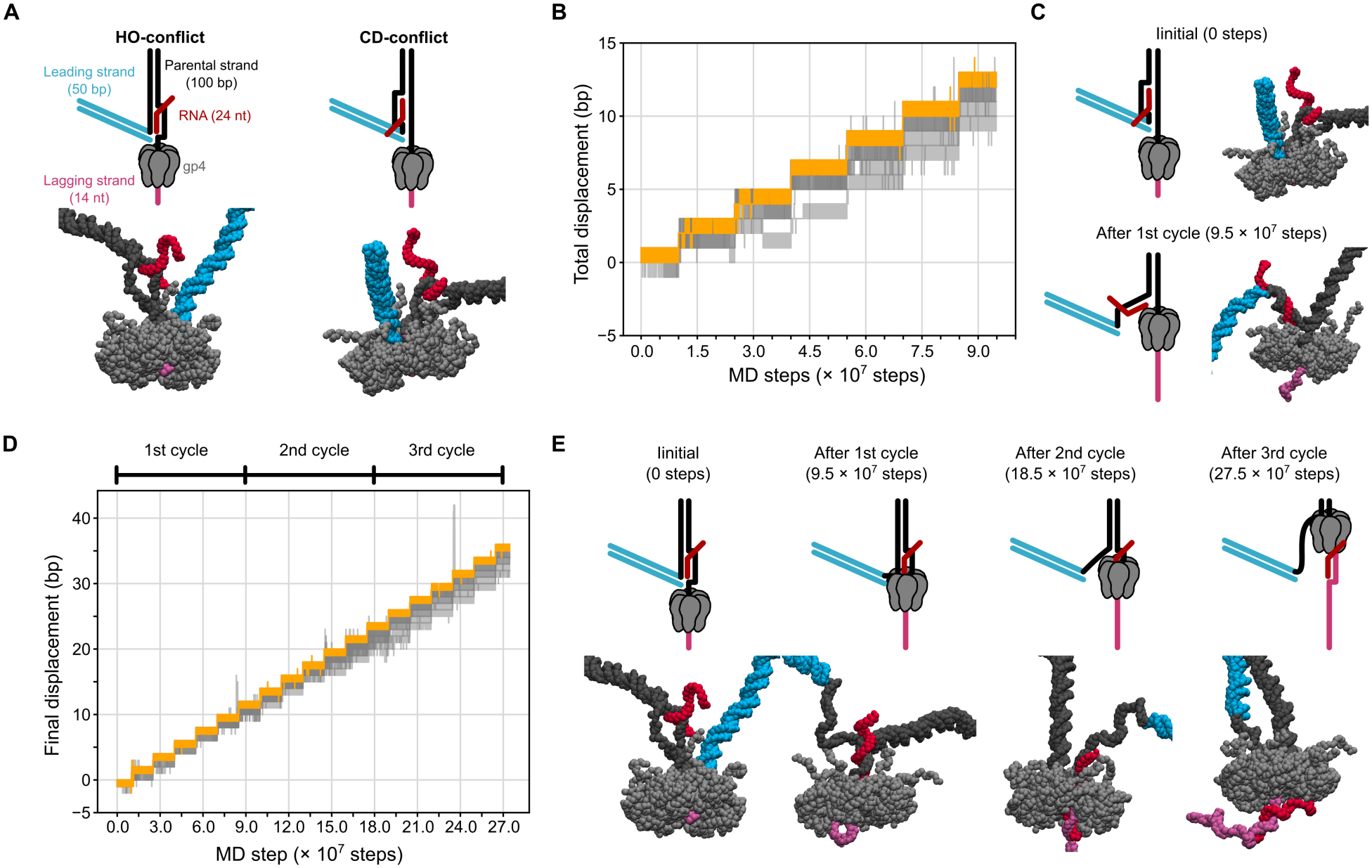
Coarse-grained molecular dynamics simulations of HO- or CD-conflict between gp4 and DNA-RNA hybrid. (**A**) Schematics (top) and initial structures (bottom) of HO- (left) and CD-conflict between gp4 and RNA on a Y-forked DNA. (**B**) Time trajectories of gp4 displacement on CD-conflict with RNA under the potential switching scheme. An orange line indicates one representative trajectory and gray lines indicate all others. (**C**) Schematics (left) and initial and final structures (right) of gp4 and RNA with the Y-forked DNA in simulations of CD-conflict under a single-cycle of potential switching. (**D**) Time trajectories of gp4 displacement on HO-conflict with 24-nt RNA under three-cycles of potential switching. An orange line indicates one representative trajectory and gray lines indicate all others. (**E**) Schematics (top) and representative structures (bottom) of gp4 and 24-nt RNA with the Y-forked DNA in simulations of HO-conflict.

In the simulations of CD-conflicts with the RNA, the helicase translocated by 12 ± 1 nt after a single cycle of the conformational switching (Fig. 7B). During the translocation, the template strand with DNA-RNA hybrid was purged from the non-template strand, and gp4 bypassed the hybrid by translocating along the non-template strand (Fig. 7C & Supplementary Movie 7A). This indicates that the replisome can bypass RNA after RNAP eviction. In this scenario we speculate that RNAP may diffuse and rebind onto the bypassed DNA-RNA hybrid. Thus, the simulation result reveals an alternative pathway for RNAP bypass during CD-conflicts. Next, we also performed 10 simulations of HO-conflicts with DNA-RNA hybrids. Unlike the simulation of the HO-conflict with RNAP, the helicase was able to translocate 12 *±* 1 nt without being impeded (Fig. 7D). After the single round of potential switching, the position of gp4 moved towards the leading edge of the DNA-RNA hybrid (Fig. 7E). Therefore, within a single-round of translocation, the helicase might not approach closely enough for the RNA to exhibit steric effects against helicase translocation. After an additional two-rounds of the conformational cycles, we observed the helicase advanced downstream, and during the final displacement the helicase advanced 34 *±* 1 nt, similar to three times of the 12-nt translocation. Furthermore, the RNA entered and passed through the central pore of the helicase (Fig. 7E & Supplementary Movie 7B). This finding indicates that the helicase can overcome DNA-RNA hybrids without evicting the RNA, suggesting that the hybrid can be a scaffold for RNAP to rebind after passage of the replisome.

After three cycles of helicase translocation, the 5’-end of the 24-nt RNA completely passed through the central pore. However, in most cases, the length of the RNA can be longer than 24-nt, depending on the length RNAP transcribed prior to the collision, and the longer RNA product could alter helicase passage through the DNA-RNA hybrid. To test how a longer RNA product might impact helicase translocation, we extended the RNA product to 100-nt and repeated the simulations of HO-conflict with the DNA-RNA hybrid. The final displacement of the helicase along the lagging strand was 32 *±* 2 nt, indicating that the translocation was comparable with the simulations using the 24-nt RNA (Supplementary Fig. 11A). Although the entire RNA product did not pass through the gp4 central pore after three rounds of potential switching, the 9-bp DNA-RNA hybrid completely passed through the pore (Supplementary Fig. 11B & Supplementary Movie 7C). These results indicate that the longer RNA has no obvious effect on helicase loading onto the hybrid. Taken together, the simulations provide a possible pathway for RNAP recycling: we speculate that following eviction of RNAP by the replisome overcomes the DNA-RNA hybrid, while the evicted RNAP remains diffuses past and rebinds the RNA-DNA hybrid behind the replisome (Fig. 8A) at which point it could resume transcription.

**Figure 8.**
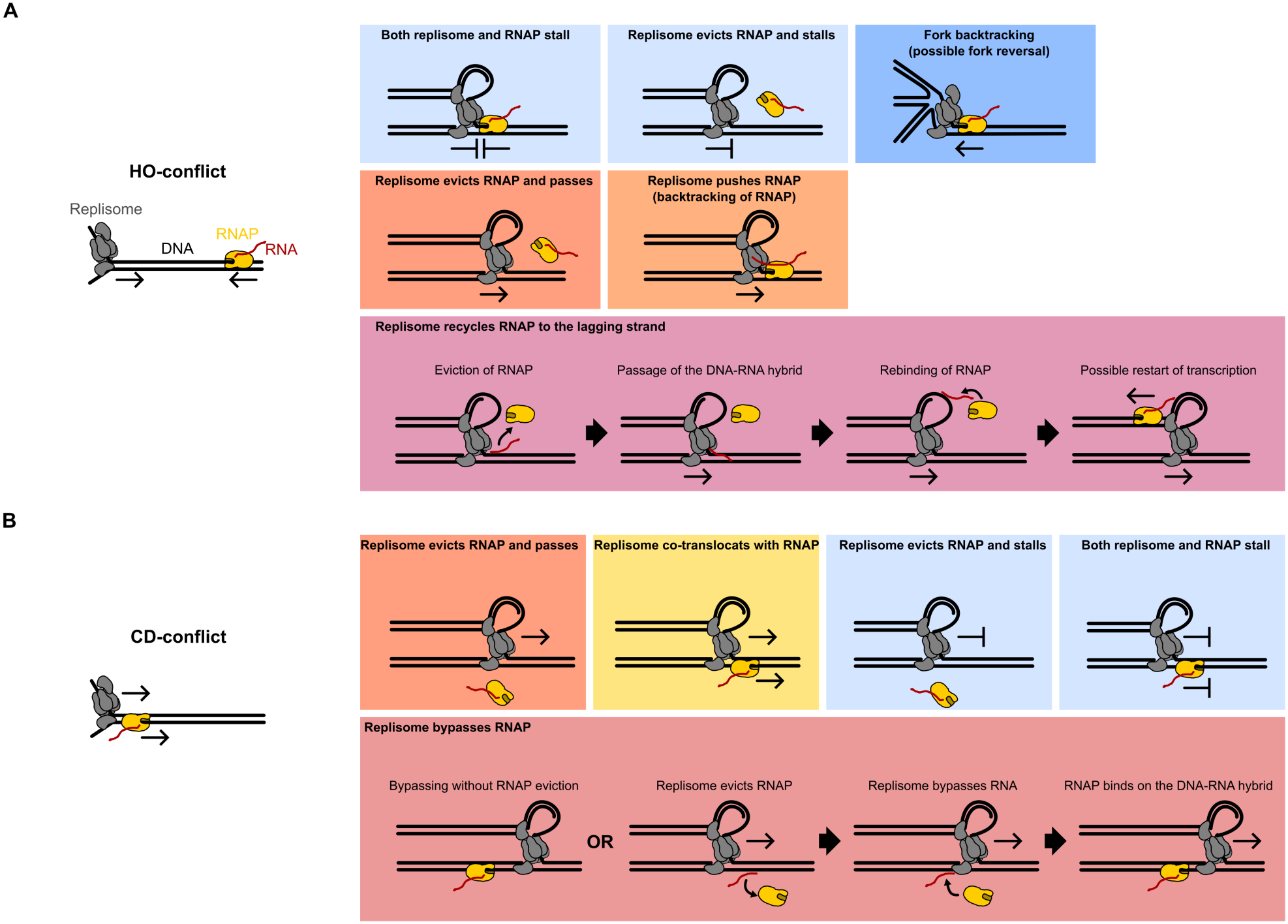
Model of the orientation-dependent outcomes of the replisome and RNAP on TRC. (**A**) On HO-conflict, trajectories are classified into six types of outcomes: (1) Both replisome and RNAP stall; (2) Replisome evicts RNAP and stalls; (3) Fork backtracking (possible fork reversal); (4) Replisome evicts RNAP and passes; (5) Replisome pushes RNAP, accompanied by RNAP backtracking; (6) Replisome recycles RNAP to the lagging strand. Replisome first evicts RNAP, but RNA transiently stayed on DNA. As the replisome progresses, the DNA-RNA hybrid enters into and passes through a central pore of a replicative helicase. If the evicted RNAP re-associate with the DNA-RNA hybrid, it can resume transcription. (**B**) On CD-conflict, trajectories are classified into five types of outcomes: (1) Replisome evicts RNAP and passes; (2) Replisome co-translocates with RNAP; (3) Replisome evicts RNAP and stalls; (4) Both replisome and RNAP stall; (5) Replisome bypasses RNAP. A gp4 helicase at the leading edge of the replisome engages the non-template strand of RNAP elongation complex, and thereby, the replisome bypasses the RNAP without its eviction by purging only the non-template strand, but not the template strand. Alternatively, even after the RNAP is evicted, RNA transiently forms a hybrid with template strand, and the replisome may bypass without eviction of RNA. The evicted RNAP can encounter the DNA-RNA hybrid, and resume transcription.

## Discussion

Our single-molecule assays directly visualized individual encounters between the replisome and RNA polymerase in both head-on and co-directional orientations (Fig. 8A & 8B). HO-conflicts caused replication fork stalling and either stalling or eviction of RNAP, thereby compromising both replication and transcription. In contrast, CD-conflicts had less severe effects on replication fork progression, often at the expense of transcription and RNAP eviction. However, co-translocation of the replisome and RNAP slowed replisome progression. In addition, our assays revealed rare events, including the replisome and RNAP pushing against each other during HO-conflicts, RNAP recycling onto the lagging strand during HO-conflicts, and replisome bypassing RNAP during CD-conflicts (Fig. 8A & 8B). Based on our coarse-grained molecular dynamics (MD) simulations, we propose possible molecular mechanisms underlying RNAP recycling and replisome bypass (Fig. 8A & 8B). During HO-conflicts, bacterial helicases necessitate RNAP eviction for continued DNA replication. However, a DNA–RNA hybrid can pass through the central pore of the helicase, potentially allowing the evicted RNAP to diffuse and rebind to the DNA–RNA hybrid (Fig. 8A). Previous studies have reported the loading of a hexameric replicative helicase onto double-stranded duplex (Kumar et al., 2021; Wasserman et al., 2019; Jeong et al., 2013), supporting the passage of a short hybrid through an already-engaged helicase (Kumar et al., 2021; Liu and Alberts, 1995; Jeong et al., 2013). During CD-conflicts, bacterial helicases translocate along the non-template strand of the transcription elongation complex, allowing the replisome to pass through the complex by displacing the non-template strand during collisions with the helicase (Fig. 8B). Because the helicase gp4 has a primase activity to synthesize an RNA primer, the replisome would restart DNA synthesis after bypassing RNAP. Previous studies have proposed a mechanism for bypassing CD-conflicts in which replisome takes over co-directional RNA product and resumes replication following RNAP eviction (Sun et al., 2018; Brüning and Marians, 2021; Liu et al., 1993). Our findings suggest additional pathways for bypassing and recovery of HO- and CD-conflicts that have not been previously identified.

HO-conflicts impaired replication fork progression more severely than CD-conflicts, consistent with previous in vivo studies. Genome-wide analyses of viral and bacterial genomes (Brewer, 1988; Dunn et al., 1983) have revealed a bias toward co-orientation of genes with replication fork movement, suggesting evolutionary pressure to minimize HO-conflicts. Our findings suggest that HO-conflicts are more likely than CD-conflicts to cause incomplete DNA replication, providing a potential mechanistic explanation for this evolutionary bias and implicating HO-conflicts as a source of genomic instability.

Although the more detrimental effects of HO-conflicts on replication and transcription have also been observed in eukaryotes, the bias toward co-orientation of protein-coding genes and replication forks is less pronounced than in viruses and bacteria (Prado and Aguilera, 2005; Deshpande and Newlon, 1996; Osmundson et al., 2017; Azvolinsky et al., 2009). This observation suggests that eukaryotes may employ additional strategies to maintain genome integrity. For example, cellular studies have shown that accessory helicases, such as Pif1 and Rrm3 (Osmundson et al., 2017; Azvolinsky et al., 2009), and nucleases, such as RNase H (Hamperl et al., 2017), contribute to TRC resolution in conjunction with the replisome. Our study using T7 proteins as a model system provides fundamental mechanistic insights into how HO- and CD-conflicts differentially affect the progression of individual replisomes and RNAPs. However, how the eukaryotic replisome resolves conflicts with eukaryotic RNAPs remains an open question. Nevertheless, our study establishes an experimental framework for real-time single-molecule visualization of TRCs that could be extended to eukaryotic systems.

R-loops are nucleic acid structures in which nascent RNA hybridizes with the template DNA strand, displacing the non-template strand and forming an extended DNA–RNA hybrid. These structures can impede replication fork progression and contribute to endogenous DNA damage and mutagenesis, potentially promoting cancer development (Kumar et al., 2021; Meng and Zou, 2025; Bayona-Feliu et al., 2023). Although our assays could not distinguish extended R-loops spanning hundreds of base pairs or more from shorter DNA–RNA hybrids associated with transcription, three-color single-molecule imaging demonstrated that the ternary complex of DNA, RNA, and RNAP acted as a barrier to replisome progression during HO-conflicts. Further studies using DNA substrates containing R-loop-prone sequences will be important for elucidating how R-loop formation affects both replication and transcription.

We also observed that a small fraction of replication forks appeared to be pushed backward by RNAP during HO-conflicts, suggesting replication fork reversal. Fork reversal is a mechanism for responding to DNA lesions and replication obstacles that can protect stalled forks and facilitate subsequent replication restart through the recruitment of repair and restart factors (Bhat and Cortez, 2018; Quinet et al., 2017). Previous studies have shown that TRCs and R-loop accumulation can promote fork reversal with the assistance of fork-remodeling factors (Quinet et al., 2017; Matos et al., 2020). Our single-molecule observations suggest a potential alternative pathway in which direct encounters with RNAP during HO-conflicts trigger fork reversal. Further studies are needed to elucidate the functional interplay among direct TRCs, R-loop accumulation, and fork-remodeling factors in fork reversal and replication restart.

Previous cellular studies have suggested that RNA polymerase II (RNAP II) can rapidly resume transcription following replication fork passage (Bruno et al., 2024; Fenstermaker et al., 2023). Here, we proposed molecular pathways for replication and transcription to overcome their HO- and CD-conflicts without complete disassembly of the transcription and replication complexes. However, these proposed mechanisms may not be directly transferable to eukaryotic systems because the eukaryotic CMG helicase translocates with 3’-to-5’polarity, opposite to the 5’-to-3’polarity of bacterial helicases (Gao and Yang, 2020; Fernandez and Berger, 2021). Given the different strand-engagement properties expected from these helicases, the eukaryotic replisome may resolve HO- and CD-conflicts through pathways opposite to those observed in our T7 system: bypass during HO conflicts and RNAP recycling during CD conflicts. Future studies using eukaryotic systems will be essential to determine whether the opposite translocation polarity of CMG alters the mechanisms of RNAP recycling and replisome bypass.

### Conclusion

In this study, we directly visualized multiple TRC pathways where the replisome and RNAP stalled or overcame conflicts in an orientation-dependent manner. Our direct imaging approach revealed that HO-conflicts with RNAP compromise DNA replication by stalling the replisome. On the other hand, CD-conflicts are less likely to inhibit completion of DNA replication. Nevertheless, co-translocation with RNAP slows down replisome progression. These observations provide mechanistic insights into why HO-conflicts present a greater threat to genomic integrity than CD-conflicts. Furthermore, we found recovery pathways that overcome TRCs by RNAP recycling onto the lagging strand during HO-conflicts, and replisome bypassing RNAP during CD-conflicts. Our TRC imaging platform can reveal previously unknown pathways involving bypass and recovery by the replisome and RNAP. Future applications of the platform using reconstitutions of the eukaryotic DNA replication and transcription machineries will provide a comprehensive understanding of TRC outcomes that ensure faithful genome duplication and maintenance.

### Limitations of the study

We used a coarse-grained model of gp4 to simulate replisome passage through transcriptional obstacles because gp4 drives DNA unwinding at the leading edge of the T7 replisome. This simplified approach allowed us to propose mechanisms by which the helicase component of the replisome overcomes transcriptional obstacles. However, quantitatively predicting all possible outcomes of TRCs remains challenging. Our model does not account for the functional coupling between gp4 and DNA polymerases, which is essential for replisome function. A recent study has indicated that this coupling enables the replisome to generate greater torque during DNA unwinding under torsional stress than gp4 alone (Jia et al., 2025). Consequently, simulations of DNA unwinding by gp4 alone may underestimate the forces exerted on RNAP during a conflict. Therefore, we could not fully visualize the process of RNAP eviction by the replisome. Furthermore, our coarse-grained model simplifies the conformational changes coupled to dTTP hydrolysis, precluding a direct mapping of simulation trajectories onto physical timescales. The duration of individual dTTP hydrolysis-coupled conformational transitions in gp4 also remains experimentally undetermined. These limitations hinder direct quantitative comparisons between simulation results and experimental observations. Nevertheless, our simulations provide mechanistic insights into how the helicase component of the replisome may overcome transcriptional obstacles during DNA replication.

## Materials and Methods

### DNA substrate preparation

The DNA substrates for single-molecule TIRF imaging of HO- and CD-TRC were created from the 28-kb plasmid DNA including a T7 promoter sequence (pMSuperCos_180), a pre-primed Y-fork DNA handle, and a double-stranded DNA handle. A single biotin was attached to the 5’-end of dsDNA handle and the 5’-end of the leading strand in the Y-fork DNA handle. The plasmid DNA were linearized with two restriction enzymes, XhoI and XbaI, and purified by gel filtration using a Sephacryl S-500 HR (Cytiva) equilibrated with gel-filtration (DNA-GF) buffer [10 mM Tris-HCl (pH 8.0), 1 mM EDTA, and 300 mM NaCl]. Peak fractions were collected, precipitated with ethanol. The DNA pellet was resuspended with IDTE buffer (10 mM Tris, 0.1 mM EDTA; IDT), and stored at 4°C until the ligation. A T7 promoter in the backbone DNA heads toward the XbaI restriction site, and thereby, we prepared a Y-fork DNA handle containing XbaI matching sequence for HO-TRC and one containing XhoI matching sequence for CD-TRC. The Y-fork DNA handle for HO-TRC and CD-TRC were created by annealing oligos (ORT-3/ORT-4/ORT-5 and ORT-4/ORT-5/ORT-13, respectively; SupplementaryTable 1) in Nuclease-Free Duplex Buffer [30 mM HEPES (pH 7.5) and 100 mM potassium acetate; IDT].

The dsDNA handles for HO-TRC and CD-TRC contains XhoI and XbaI matching sequence, respectively, and were created by annealing oligos (ORT-1/ORT-2 and ORT-1/ORT-23, respectively) in Nuclease-Free Duplex Buffer. The DNA backbone, Y-fork DNA handle, and dsDNA handle were mixed with T4 ligation buffer [50 mM Tris-HCl (pH 7.5), 10 mM MgCl2, 10 mM DTT, and 3 mM ATP] and ligated with 1,600 U of T4 DNA ligase (NEB) at 16°C overnight. Excess amount of DNA handle was removed by a Sephacryl S-500 HR equilibrated with DNA-GF buffer. Peak fractions were collected, precipitated with ethanol, and resuspended with IDTE buffer. Aliquots of the DNA substrates were flash frozen using liquid nitrogen and stored at −20°C.

### Protein purification and labeling

Recombinant T7 RNAP, gp2.5, gp4, and gp5/trx proteins were purified according to established protocols described previously (Scherr et al., 2022; Retzer et al., 2026). We described brief procedures for purification of each protein.

#### T7 RNAP-LD555/T7 RNAP-LD655

E. coli BL21(DE3) STAR were transformed with pMS173-ybbR-T7RNAP and grown in LB medium at 37°C until OD600 reach 1.0. Protein expression was induced by adding 0.1 mM IPTG and shaking at 18°C overnight. Cells were harvested by centrifugation, and lysed in Lysis buffer [30 mM HEPES-KOH (pH 8), 300 mM KCl, 10% Glycerol, 1 mM DTT, and 10 mM imidazole] by sonication. Cell debris in the lysate was removed by centrifugation, and the supernatant was applied to a HisTrap HP 5 mL (Cytiva) equilibrated with Lysis buffer. Proteins were eluted by 10–300 mM imidazole gradient. Peak fractions were collected and applied to a HiTrap Heparin HP 5 mL (Cytiva) equilibrated with Heparin buffer [30 mM HEPES-KOH (pH 8), 50 mM KCl, 10% Glycerol, and 1 mM DTT], and proteins were eluted by 50–1000 mM KCl gradient in Heparin buffer. To label T7 RNAP with LD555 and LD655, we mixed T7 RNAP, SFP synthase, and LD555-CoA or LD655-CoA at a 1:2:3 molar ratio, respectively in GF buffer [25 mM HEPES-KOH (pH 8), 150 mM KCl, 10% Glycerol, and 5 mM DTT] and incubated on ice overnight. Labeled proteins were purified on a Superdex 200 increase 10/300 gel filtration column equilibrated with GF buffer. Peak fractions were collected, flash frozen by liquid nitrogen, and stored at −80°C.

#### Gp2.5

E. coli BL21(DE3) STAR were transferred with pET17b-gp2.5 and grown in LB medium at 37°C until OD600 reach 3.0. Cells where gp2.5 was leaky expressed were harvested by centrifugation, and lysed in Lysis buffer [50 mM Tris-HCl (pH 7.5), 0.1 mM EDTA, 1 mM DTT, 10% Glycerol, and 50 mM NaCl] by sonication. Cell debris in the lysate was removed by centrifugation, and the supernatant was applied to a HiTrap Q 5 mL (Cytiva) equilibrated with Lysis buffer. Proteins were eluted by 50–1000 mM NaCl gradient in Lysis buffer. Peak fractions were collected, desalted using HiPrep 26/10 desalting column (Cytiva) equilibrated with Lysis buffer, and applied to HiTrap Heparin HP 5 mL (Cytiva) equilibrated with Lysis buffer. Proteins were washed with ATP wash buffer [50 mM Tris-HCl (pH 7.5), 1 mM EDTA, 10% Glycerol, 50 mM NaCl, 1 mM DTT, and 1 mM ATP], and eluted by 50–2000 mM NaCl gradient in Lysis buffer. Peak fractions were collected, desalted using HiPrep 26/10 desalting column (Cytiva) equilibrated with GF buffer [100 mM Tris-HCl (pH 7.5), 0.2 mM EDTA, 10% Glycerol, 50 mM NaCl, and 2 mM DTT], and applied to Superdex 200 increase 10/300 gel filtration column equilibrated with GF buffer. Peak fractions were collected, mixed with an equal volume of 100% glycerol, and stored at −20°C.

#### Gp4

E. coli HMS174(DE3) were transformed with pET11b-gp4 and grown in LB medium at 37°C until OD600 reach 1.0. Protein expression was induced by 1 mM IPTG, and an additional culture for 3 hours at 37°C. Cells were harvested by centrifugation, and lysed in Lysis buffer [20 mM Tris-HCl (pH 7.5), 5 mM EDTA, 100 mM NaCl, and 1 mM phenylmethylsulfonyl fluoride] by French press. Cell debris in the lysate was removed by centrifugation, and the supernatant was treated with polyethylene glycol, molecular weight 4000 (PEG-4000) to a final concentration of 10%. The precipitate was collected, resuspended with binding buffer [20 mM potassium phosphate (pH 6.8), 1 mM EDTA, 1 mM DTT, and 10% Glycerol], and applied to P11 phosphocellulose chromatography (Whatman). Proteins were eluted by 20–1000 mM KCl gradient in binding buffer. Peek fractions were collected, supplemented with 10 mM MgCl_2_ and applied to an ATP-agarose affinity chromatography (Sigma-Aldrich). Proteins were eluted by elution buffer [20 mM potassium phosphate (pH 6.8), 20 mM EDTA, 0.5 mM DTT, 10% Glycerol, and 500 mM KCl]. The eluate was pooled, concentrated to approximately 10 µM, and dialyzed against storage buffer [20 mM potassium phosphate (pH 7.5), 0.1 mM DTT, 0.1 mM EDTA, and 50% Glycerol]. We ensured that the final concentration was above 15 µM, and stored at −80°C.

#### Gp5-LD655/trx

E. coli BL21(DE3) STAR were transferred with pRSFDuet-ybbR-gp5 and pETDuet-Thioredoxin (trx) and grown in TB medium at 37°C until OD600 reach 1.0. Protein expression was induced by 1 mM IPTG and an additional culture for 4 hours at 37°C. Cells were harvested and lysed in Lysis buffer [25 mM HEPES-KOH (pH 8.0), 1 mM DTT, 5% Glycerol, 500 mM KCl, and 20 mM imidazole] by freeze-thaw cycle and sonication. Cell debris in the lysate was removed by centrifugation, and the supernatant was applied to a HisTrap HP 5 mL (Cytiva) equilibrated with Lysis buffer. Protiens were eluted by 20–250 mM imidazole gradient in Lysis buffer. Peak fractions were collected, and desalted using HiPrep 26/10 desalting column (Cytiva) equilibrated with Lysis buffer. The fractions were pooled, incubated overnight at 4°C with Tabacco Etch Virus (TEV) protease and DNase to cleave His-tag, and passed through a HisTrap to remove the cleaved tag and undigested proteins. A flow-through was applied to a HiTrap Heparin HP 5 mL equilibrated with Lysis buffer, and proteins were eluted by 200–1000 mM KCl gradient in Lysis buffer. Peak fractions were collected and applied to Superdex S-200 increase 10/300 gel filtration column equilibrated with GF buffer [25 mM HEPES-KOH (pH 8.0), 1 mM DTT, 10% Glycerol, 150 mM KCl, and 0.1 mM EDTA]. To label gp5 with LD655, we mixed gp5, SFP synthase, and LD555-CoA or LD655-CoA at a 1:1:1.5 molar ratio, respectively in GF buffer supplemented with 10 mM MgCl_2_ and incubated at 30°C for 2 hours. Labeled proteins were purified on a Superdex 200 increase 10/300 gel filtration column equilibrated with GF buffer. Peak fractions were collected, flash frozen by liquid nitrogen, and stored at −80°C.

### Single-molecule microscopy experiment

We functionalized mPEG and Biotin-PEG to glass coverslips (22 mm *×* 22 mm, Marienfeld) to immobilize the DNA substrates on the surface through streptavidin-biotin interactions. Glass coverslips were cleaned with a Zepto plasma cleaner, and transferred into acetone with 2% 3-aminopropyltriethoxysilane and incubated for 2 min in a sonication bath. The reaction was quenched by an excess of ultrapure water, dried with compressed air, and baked at 110°C for 1 hour. The silanized coverslips were covered with a fresh solution of 0.6% (w/v) Biotin-PEG-succinimidyl carbonate (MW 5000) and 15% mPEG-succinimidyl carbonate (MW 5000) in 100 mM NaHCO_3_ and incubated overnight at room temperature. The coverslips were washed and rinsed with ultrapure water, dried and incubated again with a fresh Biotin-PEG/mPEG solution as described above. Functionalized PEG-Biotin slides were washed, dried again, and stored under vacuum until use.

A functionalized microscope slide was covered with 0.2 mg/mL streptavidin in blocking buffer [20 mM Tris-HCl (pH 7.5), 50 mM NaCl, 2 mM EDTA, 0.2 mg/mL BSA, and 0.005% Tween20] for 15 minutes at room temperature. The slide was washed, rinsed with ultrapure water, dried by compressed air, and placed on top of a polydimethylsiloxane block, generating a 0.5 mm wide and 0.1 mm height flow cell. Two polyethylene tubes with an inner diameter of 0.58 mm were inserted on either end of the flow cell. We rinsed the assembled flow cell with blocking buffer for 15 minutes, and introduced 5 pM of a DNA substrate into the cell at a rate of 17 *µ*L/min for 26 minutes in reaction buffer [40 mM Tris-HCl (pH 7.4), 50 mM potassium glutamate, 10 mM MgCl_2_, 0.2 mg/mL BSA, and 10 mM DTT] supplemented with 200 *µ*M chloroquine. Excess amount of unbound DNA was flushed out with 200 *µ*L of equilibrium buffer (reaction buffer supplemented with 300 *µ*M ATP/CTP/GTP, 600 *µ*M dNTPs, 40 U of RNase Inhibitor) at a flow rate of 50 *µ*L/min. For two-colors imaging conditions, equilibrium buffer was supplemented with 50 nM SYTOX Orange.

To assemble T7 RNAP on a T7 promoter in the DNA tethered onto the coverslip, we introduced 5 nM of T7 RNAP-LD555 or T7 RNAP-LD655 into the cell at a rate of 50 *µ*L/min for 3 minutes in equilibrium buffer. After incubation for 15 minutes at 25 °C, excess amount of T7 RNAP was flushed out with 150 µL of equilibrium buffer at a rate of 150 *µ*L/min.

To synchronize T7 transcription and replication reactions, we introduced 2.5 nM gp4 (hexamer), 20 nM gp5/trx or gp5-LD655/trx, and 750 nM gp2.5 in TRC buffer (equilibrium buffer supplemented with 300 *µ*M CTP) into the cell at a rate of 150 *µ*L/min for 1 minute, and stopped the buffer flow during imaging. For the three-colors imaging condition, TRC buffer was supplemented with 10 nM SYTO RNASelect. For a transverse flow imaging condition, we introduced the proteins into cell by a buffer flow perpendicular to the stretched DNA at a rate of 150 *µ*L/min for 30 seconds, and changed the flow rate to 20 *µ*L/min during imaging.

All experiments were performed on a micromirror TIRF microscope from Mad City Labs (MCL, Madison, WI, USA) with custom modifications as previously described. The microscope was equipped with an Apo N TIRF 60× oil-immersion objective (numerical aperture 1.49, Olympus). The imaging temperature in all experiments were maintained at 25°C under a control by a microscope stage heater. LD555 and SYTOX Orange dye were excited with a 532-nm laser while LD655 and SYTO RNASelect dye were excited with a 637-nm and 488-nm lasers, respectively. Emission filters of ZET532/640 m and 488/561 m (Chroma) were used for removing residual scattered light from excitation and to separate signal. Emission light was split at 635 nm (T635lpxr; Chroma) and collected on an Andor iXon Life 888 EMCCD camera. Fluorescently labeled molecules were visualized sequentially every 5 to 10 seconds with a 100 milli-seconds integration time for 30 minutes. All microscope parts were controlled by Micromanager v2.0.3 (Edelstein et al., 2010; D. Edelstein et al., 2014) and custom BeanShell scripts.

### Single-molecule data analysis

All raw data of single-molecule imaging were processed in Fiji (Schindelin et al., 2012) with Molecule Archive Suite (Mars) plugin (Huisjes et al., 2022). Individual channels were split, and fluorescent intensity in the images was corrected using BaSiC tool (Peng et al., 2017), based on a sparse and low-rank decomposition. We first generated a DNA Molecule Archive to fit a position of individual DNA molecule, and a Single Molecule Archive to track positions of individual protein molecules or individual lagging-strand products along the DNA stretch. The positions of the DNA blob, gp5-LD655, T7 RNAP-LD655, and T7 RNAP-LD555 was fitted with a kinetic change-point algorithm (Hill et al., 2018). Rates of the T7 replisome lower than 15 bp/sec were eight-fold reduction compared to the mean rate, and considered as stalling or pausing events.

The number of labeled proteins in the replisome was quantified by normalizing an integrated intensity by an average intensity of single protein immobilized on a surface. The average intensity was quantified by analyzing a size of single bleaching step for each experiment. The fluorescence intensity at a spot was integrated within a radius of 2 pixels, and the local background between a radius of 2 pixels and 4 pixels was subtracted from the integrated intensity.

As the T7 replisome progressed and synthesized the lagging strand DNA, a long DNA stretch was more broadly diffused around a replication fork than a single LD555 or LD655 dye. The intensity strength of the DNA blob was integrated within a radius of 3 pixels, and the local background between a radius of 3 pixels and 6 pixels was subtracted from the integrated intensity.

### Coarse-grained molecular models

We employed coarse-grained protein model where each amino acid is represented by a single bead located at the Cα atom. Residue-residue interaction within a single protein or a protein complex was modeled using the AICG2+ potential (Li et al., 2014), which stabilizes a given reference structure and reproduces native fluctuations. For coarse-grained DNA model, each nucleotide is represented using three beads located at a center-of-mass of the base, sugar, and phosphate groups. The 3SPN.2 potential (Hinckley et al., 2013) was applied to stabilize the B-form DNA conformation, persistent length, and melting temperatures of both single-stranded DNA and dsDNA. Coarse-grained RNA model is also represented using three beads located at a center-of-mass of the base, sugar, and phosphate groups. The interactions to stabilize an RNA reference structure were modeled with structure-based potentials developed in a previous study (Hori and Takada, 2012). The structural models of proteins were constructed from cryo-EM and X-ray structures (Gao et al., 2019; Yin and Steitz, 2004). Reference structures for helicase domains of gp4 (residues 263–566) was constructed from three cryo-EM structures with different DNA-binding states (PDB IDs: 6N7N, 6N7S, and 6N7T). T7 RNAP was modeled using an X-ray structure (PDB ID: 1S76). The initial conformations of intrinsically disordered regions (IDRs), which are unidentified in the cryo-EM or X-ray density maps, were determined using MODELLER (Fiser and Šali, 2003) as random-coils. The coarse-grained model of 9 nt of RNA was constructed based on the X-ray structure of DNA/RNA/T7 RNAP ternary complex (Yin and Steitz, 2004) (PDB ID: 1S76). The coarse-grained models of 24 nt and 100 nt of RNA were constructed based on the solution-NMR structure (Hantz et al., 2001) (PDB ID: 1EFS). Model parameters within the RNA molecule were calibrated to reproduce conformational fluctuations around native structures of RNA and RNA-protein complexes.

We constructed a reference structure of a Y-forked DNA substrate using the 3DNA software (Lu and Olson, 2008). The DNA substrate comprises 100 bp (parental) and 50 bp (leading) of dsDNA along with 14 nt and 6 nt of ssDNA on the lagging and leading strands, respectively. A gp4 helicase engaged the lagging-strand ssDNA at the forked junction in the initial configuration. T7 RNAP, which forms a transcription bubble over a 28 bp dsDNA region, was positioned on the parental strand dsDNA at the forked junction. RNA hybrids with ssDNA and forms a DNA-RNA-T7 RNAP ternary complex.

Intermolecular interactions were modeled primarily by electrostatic and excluded volume interactions. However, these interactions were insufficient to stabilize gp4-DNA, T7 RNAP-DNA, T7 RNAP-RNA, DNA-RNA interfaces. We supplemented the interactions with additional structure-based potentials. For gp4-DNA interactions, coarse-grained hydrogen-bonding potentials (Niina et al., 2017) were applied to amino acid-phosphate pair forming hydrogen bonds in the reference structures (PDB IDs: 6N7N, 6N7S, and 6N7T). The interaction strength was calibrated to reproduce translocation along ssDNA and unwinding of dsDNA. For T7 RNAP-DNA and T7 RNAP-RNA interactions, we applied AICG2+ potentials (Li et al., 2014) to residue-nucleotide pairs identified in the reference structure (PDB ID: 1S76). The interaction strength was calibrated to reproduce fluctuations around the native structure which were observed in 100 ns of all-atomic MD simulations of a DNA-RNA-T7 RNAP ternary complex. For DNA-RNA interactions, we applied AICG2+ potentials (Li et al., 2014) identified in the reference structure (PDB ID: 1S76). The interaction strength was calibrated to reproduce a free-energy difference of DNA-RNA hybridization among all possible 9-nt sequences (−11.6 *±* 2.5 kcal/mol) (Banerjee et al., 2020).

Electrostatic interactions were modeled using Debye–Hückel theory. To reproduce electrostatic surface potential around all-atom structures, we conducted the RESPAC calculation (Terakawa and Takada, 2014) and assign partial charges on protein surface beads. This treatment has been successfully applied to accurately simulate dynamics of protein-DNA complexes. For IDRs, which does not have a single and well-defined surface, integer charges were applied: +1e for lysine and arginine, and −1e for aspartic acid and glutamic acid. For DNA and RNA, phosphate groups were assigned a charge of −0.6e for intra-DNA interactions to account for counterion condensation around the single-stranded nucleic acid backbone. For protein-DNA interactions, phosphate charges were set to −1e to reflect counterion release upon complex formation.

### Molecular dynamics simulations using coarse-grained models

We reproduced conformational changes of gp4 helicase domains during ATP-hydrolysis and ADP/ATP exchange cycles by sequentially switching the underlying energy potentials. Simulations were initiated in the configuration of State 1, and the AICG2+ potentials were sequentially updated to represent transition through States 2, 3, … 18, and back to State 1.

We employed Langevin dynamics with implicit solvent treatment to integrate the equations of motion with a timestep of 0.3 CafeMol time unit (approximately 0.015 ns). All simulations were performed at a monovalent ion concentration of 150 mM, a temperature of 300 K, and a friction coefficient of 0.843. The dielectric constant of the solvent was computed using an empirical formula derived by Stogryn (Stogryn, 1971) as a function of temperature and ionic strength. The interval for conformational switching of gp4 helicase domains was set to 5.0 × 10^6^ steps. All simulations were carried out using OpenCafeMol (Murata et al., 2025; Yamauchi et al., 2026). All the structural snapshots and movies were visualized by PyMol (Schrödinger and DeLano, 2020) and VMD (Humphrey et al., 1996).

### Calibration of interactions among a DNA-RNA-T7 RNAP ternary complex

To optimize strength of intermolecular interactions among a DNA-RNA-T7 RNAP ternary complex, we performed a fluctuation matching calculation, which updates interaction parameters through iterative coarse-grained MD simulations, and fits conformational fluctuations to those in all-atomic MD simulations. An initial structure of a DNA-RNA-T7 RNAP ternary complex was prepared based on the X-ray structure (PDB ID: 1S76). The initial configurations of missing residues were constructed using MODELLER as described above. A magnesium ion, and an ATP molecule observed in the structure were included in the simulations. We appended potassium chloride into the system so that the final concentration becomes 150 mM.

All-atomic MD simulations were carried out using GROMACS (Abraham et al., 2015), which is supplemented with CHARMM36m forcefields (Huang et al., 2017) for DNA, RNA, T7 RNAP, and ATP molecules. We employed a modified version of the TIP3P water model, which are parameterized for the CHARMM36m forcefields. Electrostatic interactions were calculated using the particle mesh Ewald (PME) method (Darden et al., 1993; Essmann et al., 1995). We set the cutoff distance for non-bonded interactions to 1 nm. Covalent bonds between hydrogen and heavy atoms were constrained using LINCS algorithm (Hess et al., 1997). We employed a leap-frog algorithm (Van Gunsteren and Berendsen, 1988) for integrating the equations of motions with a timestep of 2 fs. The simulation temperature was controlled at 300 K using a velocity-rescaling thermostat (Bussi et al., 2007), and the pressure was controlled at 1 bar with a Parrinello-Rahman barostat (Parrinello and Rahman, 1981). We performed five 100 ns production runs after energy minimization of the system.

From all-atomic MD trajectories, we extracted a set of coordinates of coarse-grained beads, and computed the mean-square fluctuation (MSF) of intermolecular bonds among the DNA-RNA-T7 RNAP ternary complex. At each iteration of parameter learning for coarse-grained model, we performed a MD simulation using a coarse-grained model of the ternary complex and computed the MSF in the same manner. The interaction strength at the Ith geration *ϵ*^(*I*)^ was updated as,

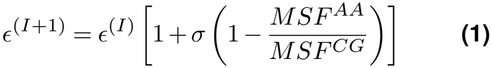

where *σ* is the damping factor set to 0.2, and MSF^AA^ and MSF^CG^ are the MSF calculated from all-atomic and coarse-grained MD simulations. In the parameter optimization procedure, simulation time-step in each iteration of coarse-grained MD simulations was set to 1.0 × 10^7^ steps, and a total of 40 iterations were completed.

## Acknowledgement

We would like to thank members of the Structure and Dynamics of Molecular Machines laboratory at Technical University of Munich for discussion and assistance throughout this work. This work was supported by a consolidator grant from the European research council (Project Number: 101125005, ChromoMemInMotion to K.E.D.), and the Japan Society for the Promotion of Science (JSPS) Overseas Research Fellowship (to F.N.).

## Author contributions

F.N. and K.E.D. designed the project. F.N. performed single-molecule fluorescence microscope experiments, molecular dynamics simulations and their analysis. F.N., M.T., L.T.R., and S.M.H prepared materials for the experiments. F.N., and K.E.D. developed the Mars software for analysis of the experiments. F.N., and K.E.D. co-wrote the manuscript.

## Supplementary Figures

**Supplementary Figure 1.**
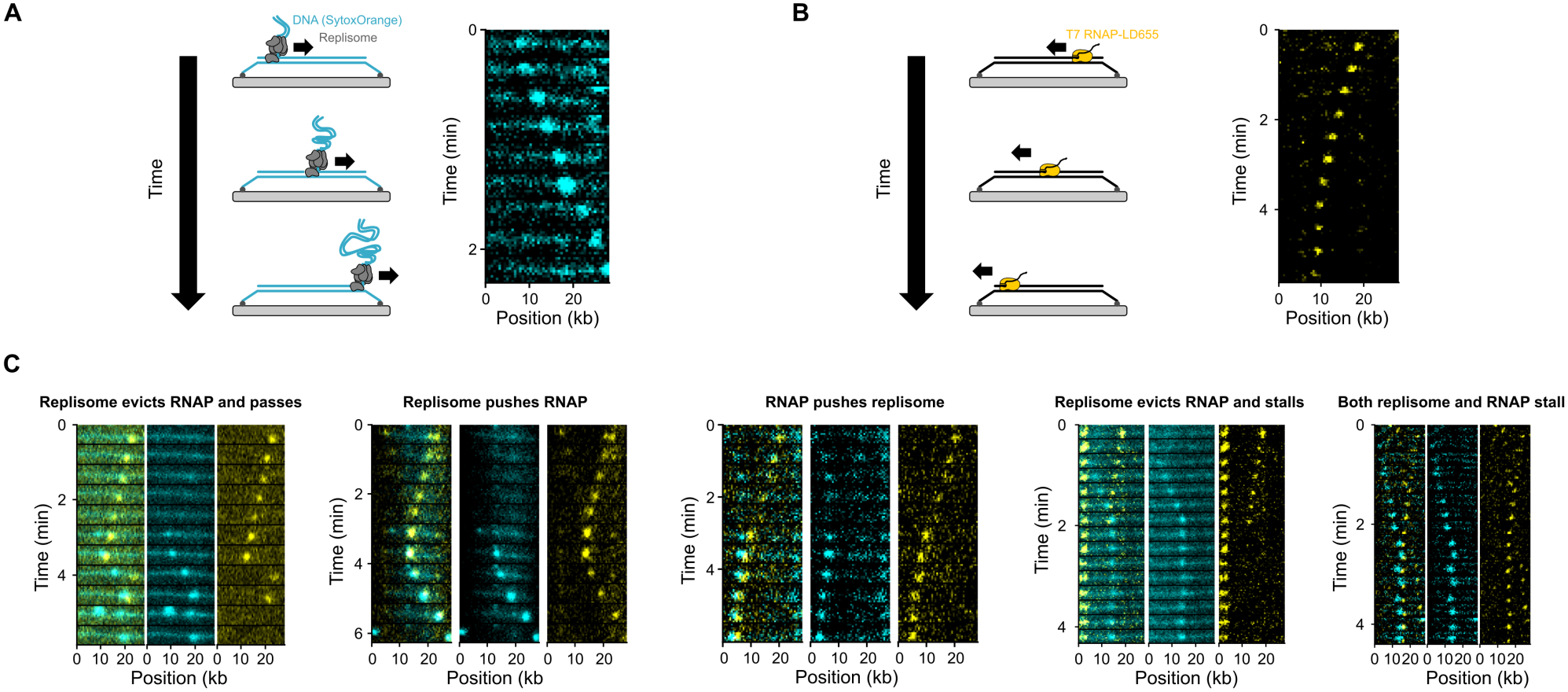
Single-molecule TIRF microscope assays to visualize transcription and replication reactions. (**A**) Schematic and representative montage of DNA replication reaction by bacteriophage T7 replisome. (**B**) Schematic and representative montage of transcription reaction by bacteriophage T7 RNAP. (**C**) Other representative montages of five outcomes on HO-conflict between the replisome and RNAP.

**Supplementary Figure 2.**
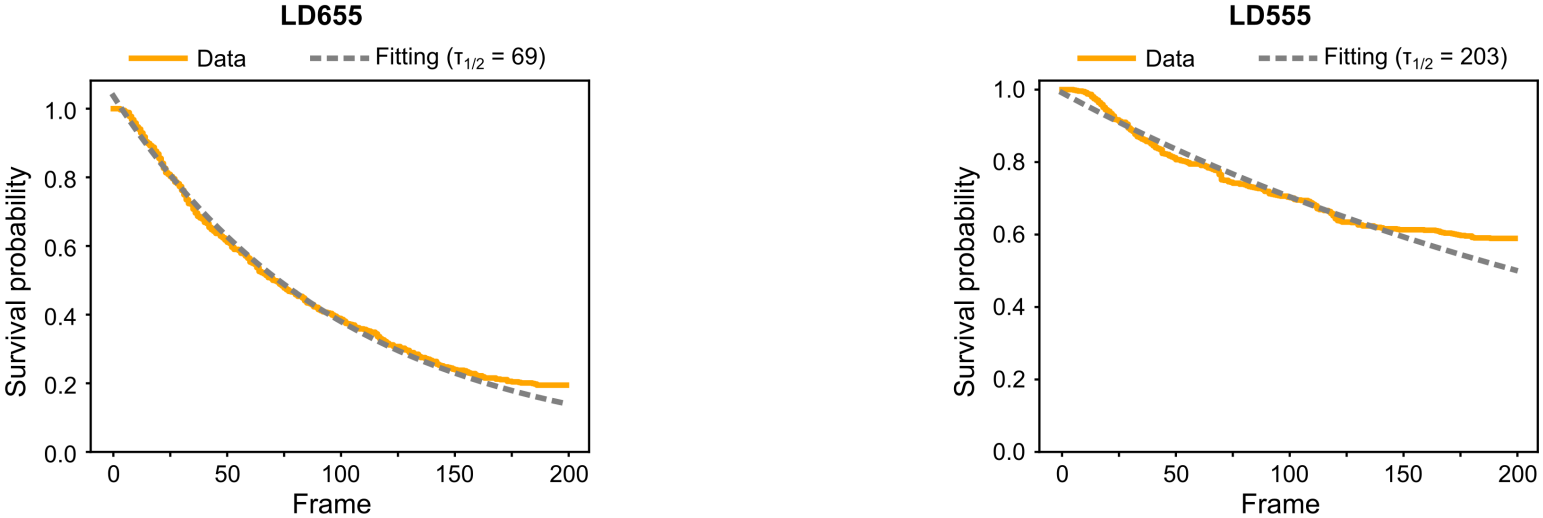
Life-time of surface-bound dye which is conjugated with RNAP. Orange line indicates a survival probability curve of photobleaching of LD655- (left) and LD555-dye (right). Gray dot line indicates an exponential fit to the survival probability curve.

**Supplementary Figure 3.**
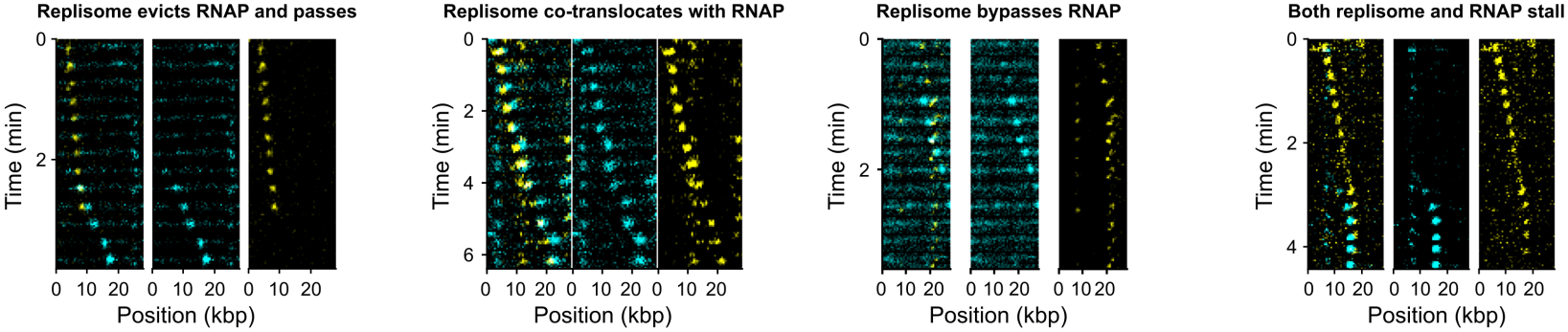
Single-molecule TIRF microscope assays of CD-conflict between the replisome and RNAP. Other representative montages of CD-conflict between the replisome and RNAP.

**Supplementary Figure 4.**
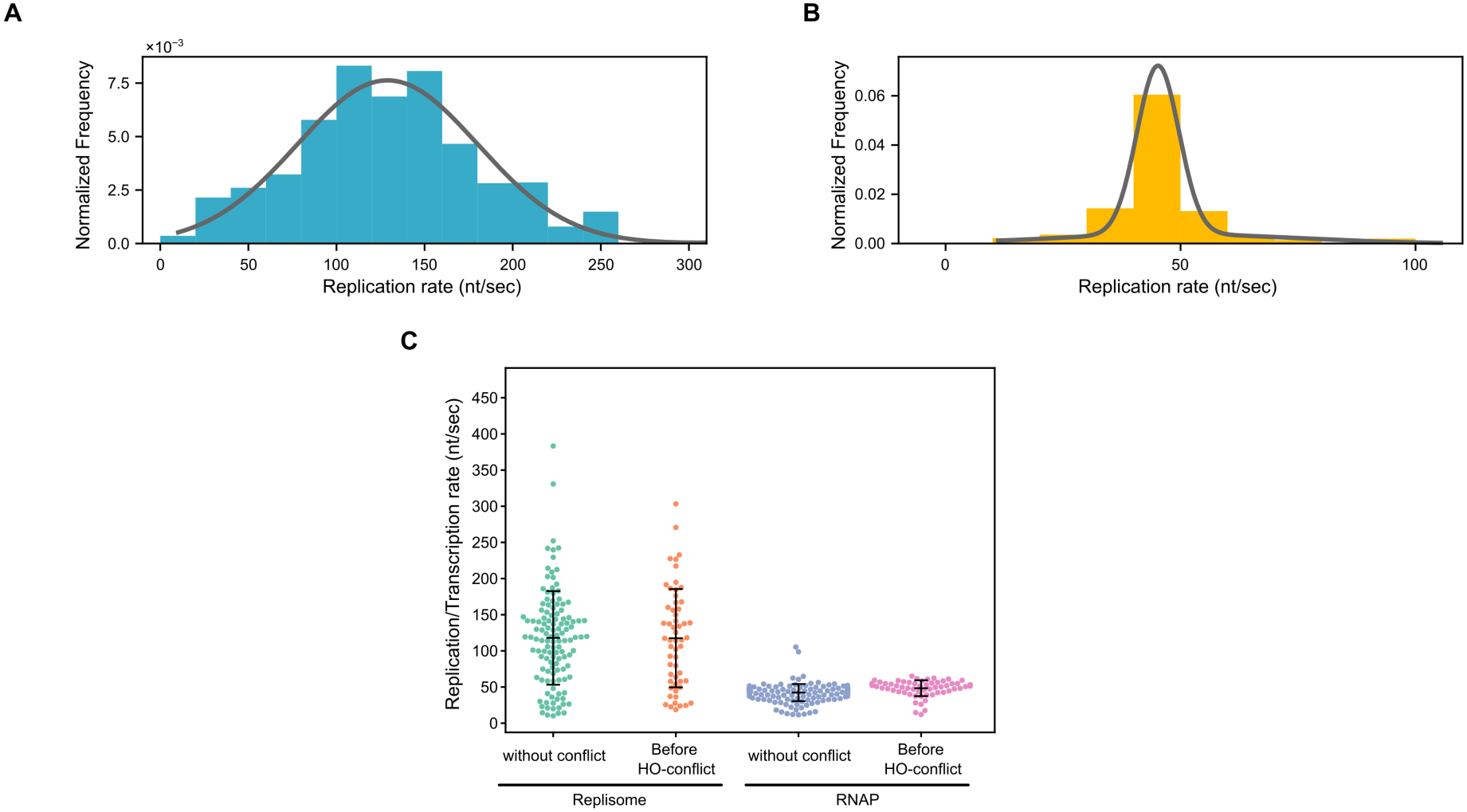
Velocity analysis on the replisome and RNAP. (**A & B**) Rate distribution of the replisome (A) and RNAP (B) without conflict weighted by the length along which the replisome moved. The maximum likelihood fitting was used to fit the distribution with Gaussian function. (**C**) Velocity of the replisome without conflict (green) and before HO-conflict with RNAP (orange), and velocity of RNAP without conflict (blue) and before HO-conflict with the replisome (magenta). Error bars represent mean ± standard deviation.

**Supplementary Figure 5.**
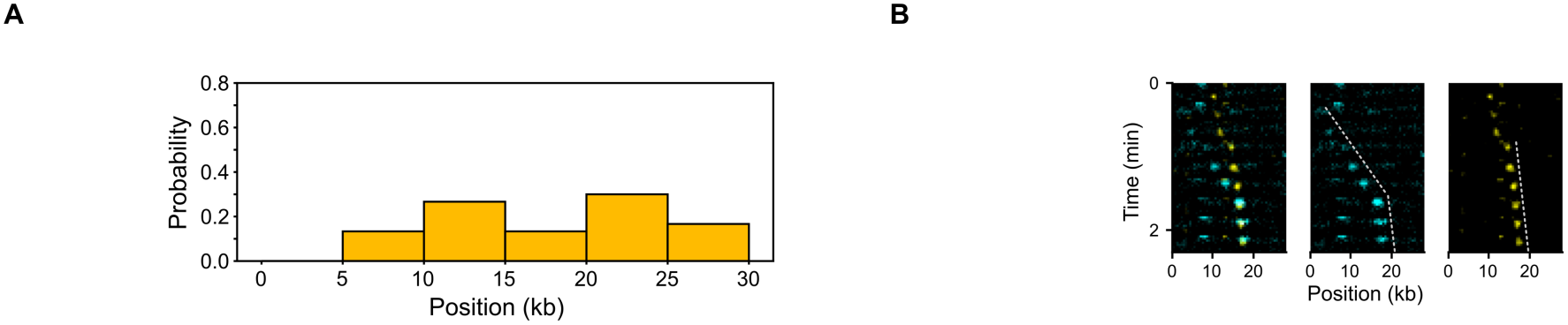
Analysis on smTIRF trajectories of CD-conflict between a replication fork and RNAP. (**A**) Distribution of positions at end-point of replication (top) and transcription (bottom) in the co-translocating trajectories of CD-conflict. (**B**) Another representative montage where the replisome slowed down after CD-conflict and during co-translocation with RNAP. Gray dot lines represent a shift of velocity of the replisome and RNAP before and after the conflict.

**Supplementary Figure 6.**
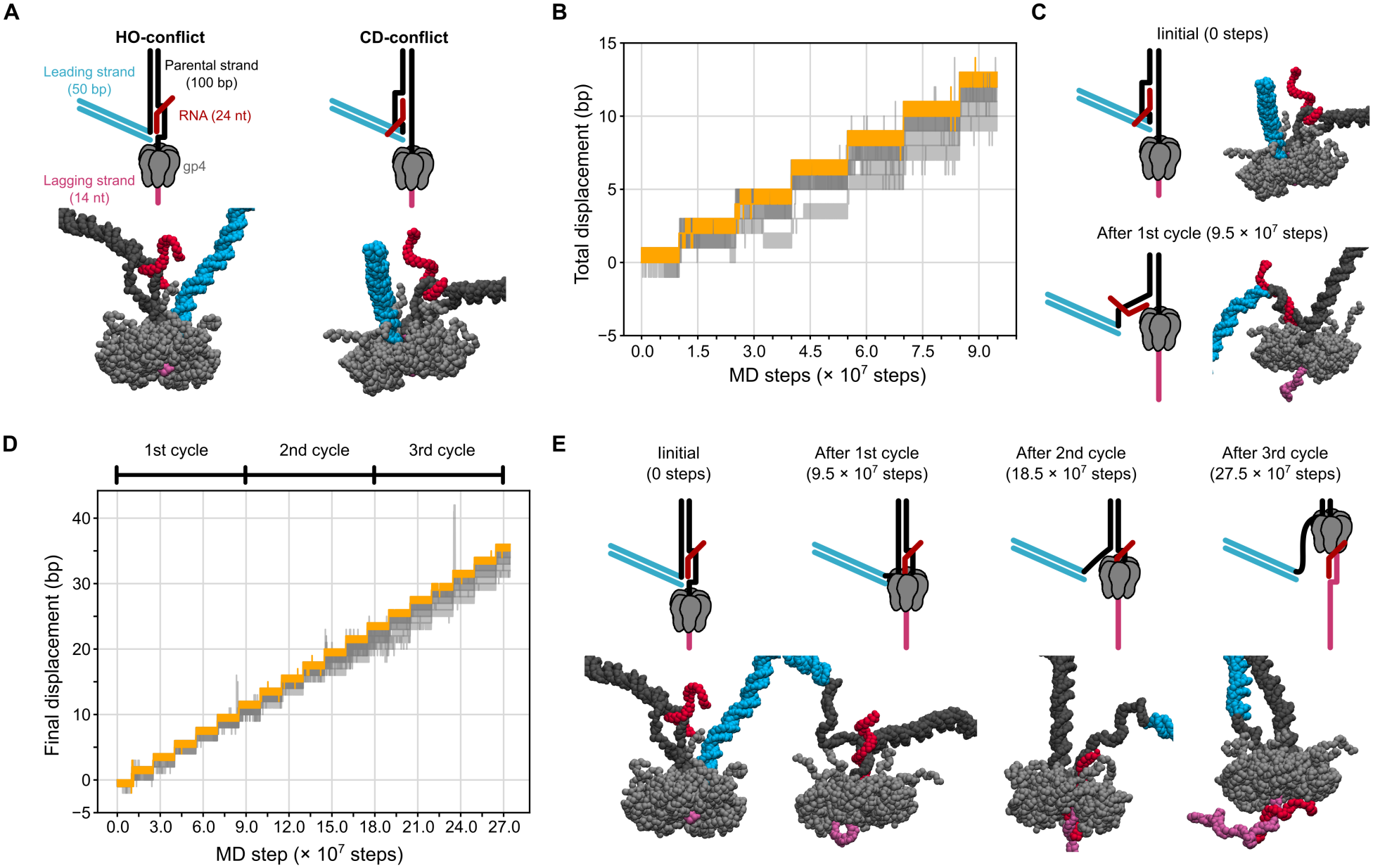
The smTIRF microscope assays with three-color labelling scheme. (**A & B**) Representative kymographs of T7 transcription with 10 nM SYTO RNASelect (A) and without SYTO RNASelect (B). (**C**) Representative kymograph of T7 replication using gp5-LD655.

**Supplementary Figure 7.**
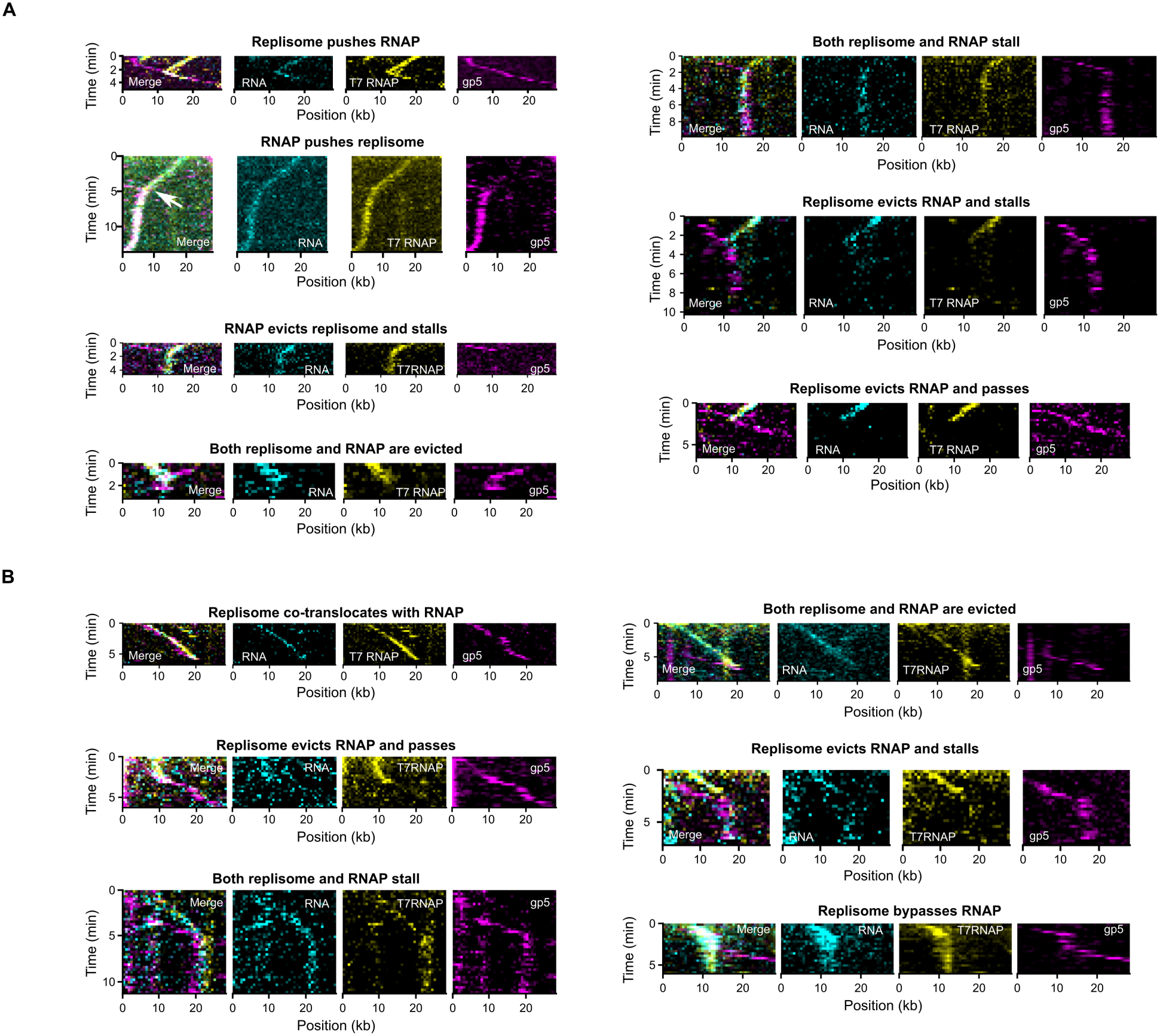
The smTIRF microscope assays of TRC with three-color labelling scheme. (**A & B**) Other representative kymographs of HO-conflict (A) and CD-conflict (B) with three-color labelling scheme.

**Supplementary Figure 8.**
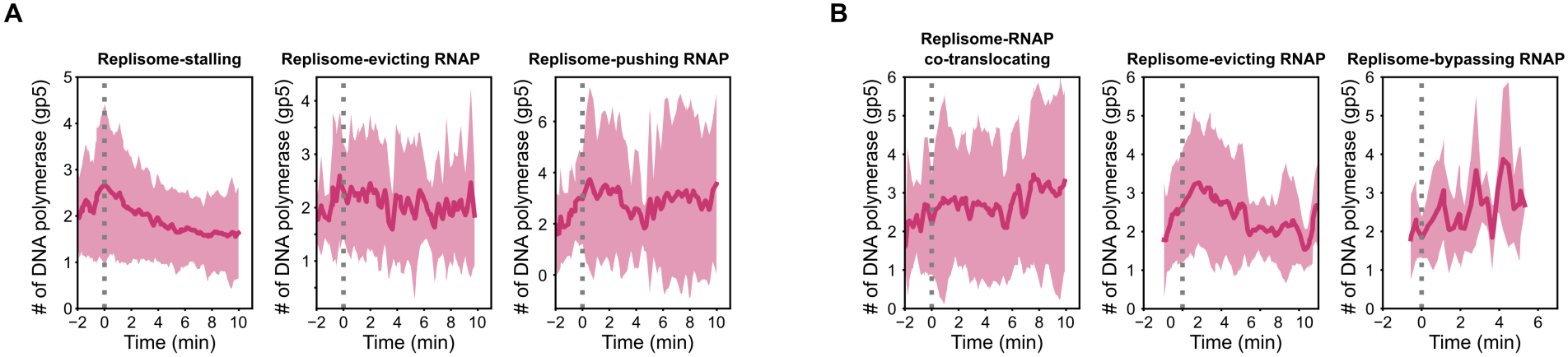
Analysis on the number of gp5 at a replication fork during TRC. (**A & B**) Time series of the number of gp5 at a replication fork during HO-conflict (A) and CD-conflict (B). Deep magenta line and light magenta areas indicate mean ± standard deviation of the gp5 number among the trajectories.

**Supplementary Figure 9.**
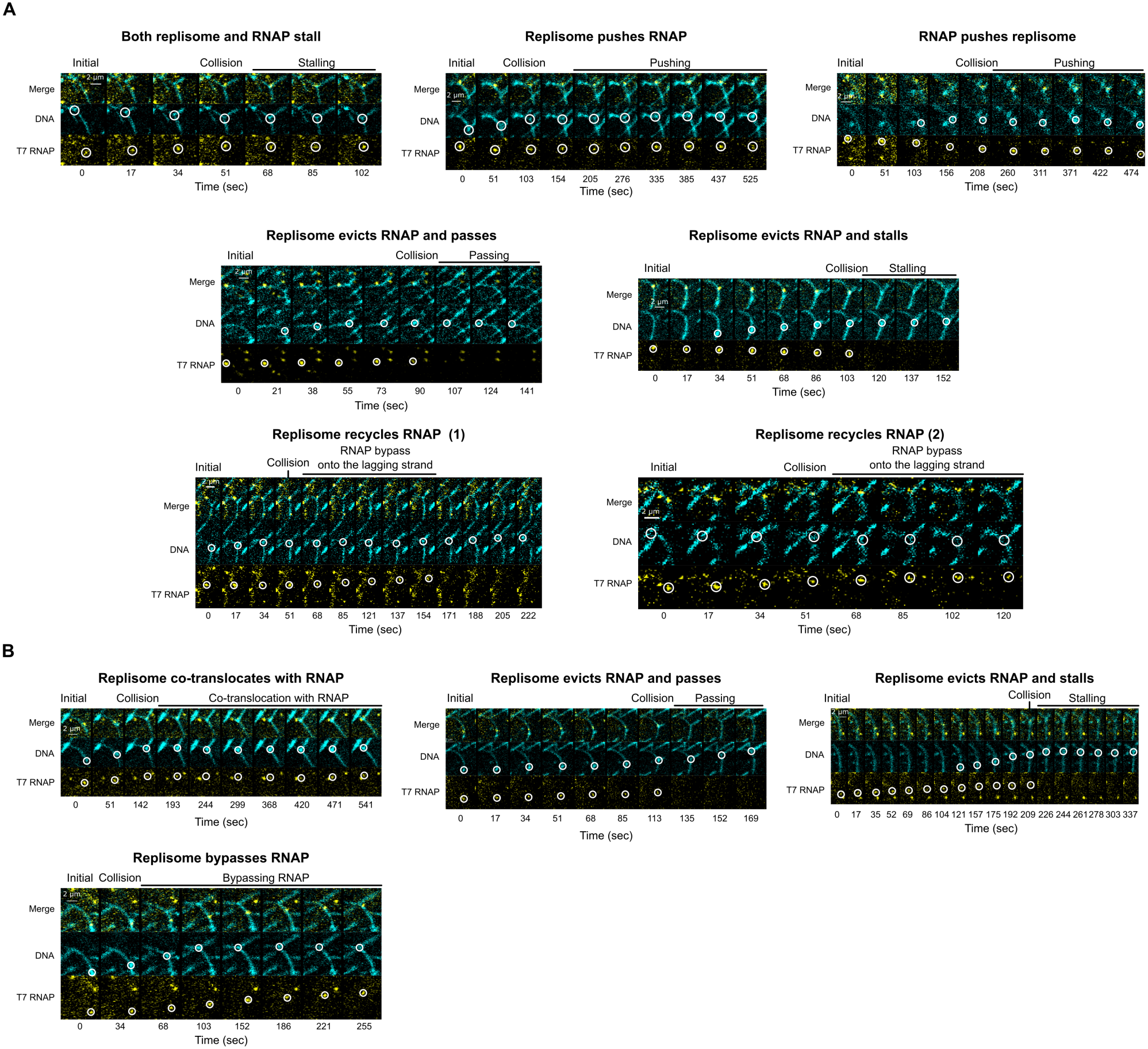
The smTIRF microscope assays of TRC under a transverse buffer flow. (**A & B**) Other representative montages of HO-conflict (A) and CD-conflict (B) under the transverse flow. White open circles point out positions of RNAP on the DNA and replication fork junction

**Supplementary Figure 10.**
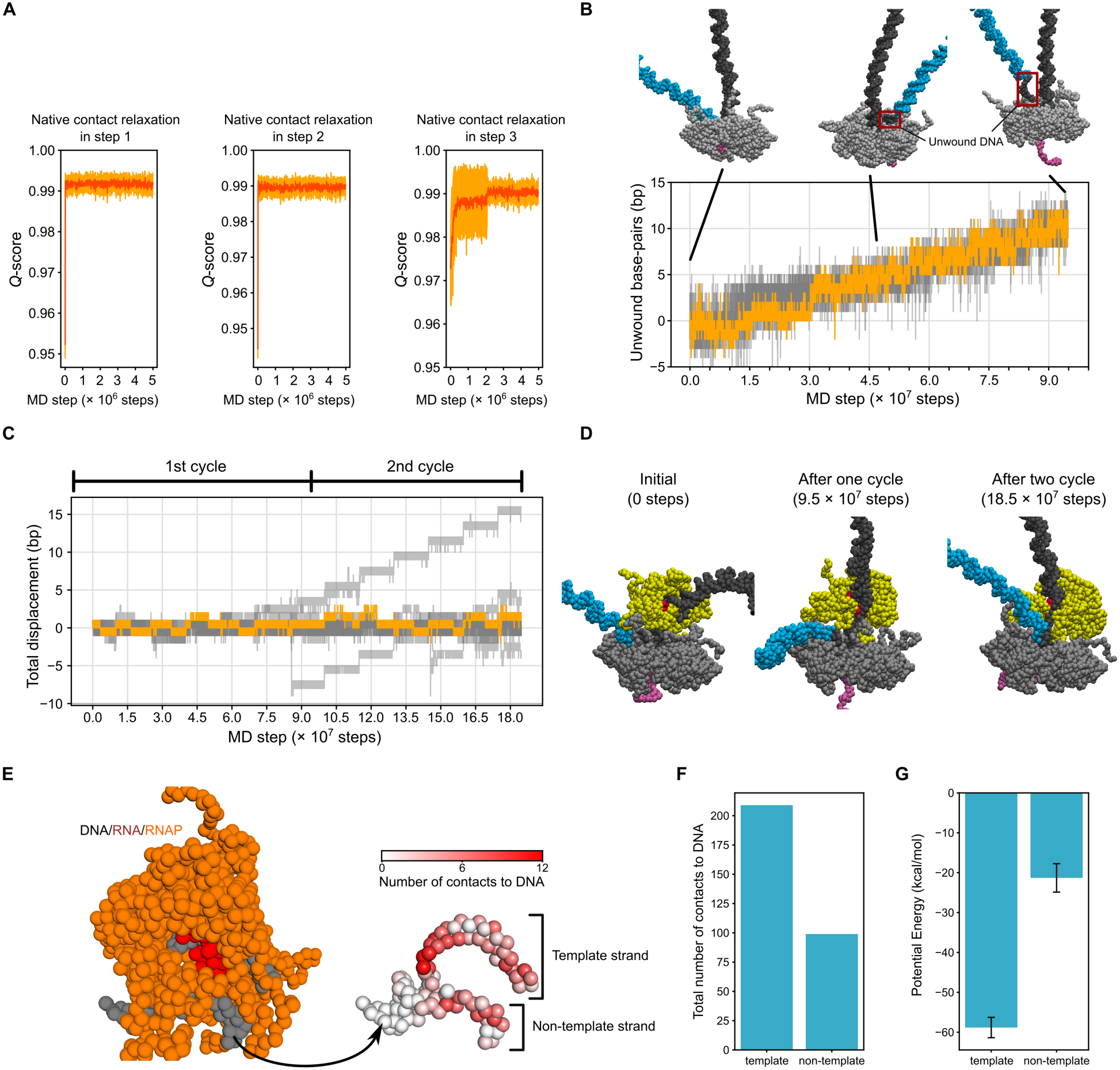
Coarse-grained molecular dynamics simulations of HO- and CD-conflict between gp4 and T7 RNAP. (**A**) Recovery of Q-score at the conformational switching step 1, 2, and 3. Q-score is defined as the ratio of the number of residue-residue contacts in simulations to the number of natively formed contacts in the reference structure. Red lines and orange areas represent mean *±* standard deviation. (**B**) Representative snapshots of gp4 with the Y-fork DNA substrate and time trajectories of dsDNA unwinding by gp4 under the potential switching scheme. An orange line indicates one representative trajectory and gray lines indicate all others. (**C**) Time trajectories of gp4 displacement under the potential switching scheme. An orange line indicates one representative trajectory showing that gp4 translocation was blocked by RNAP while gray lines indicate all others. (**D**) Representative snapshots of a trajectory where gp4 translocation was blocked by the CD-colliding RNAP at an initial frame (left), after one cycle of potential switching (middle), and after two cycles (right). (**E**) Full complex of a DNA-RNA-T7 RNAP ternary complex (left) and mapping of the number of residue-residue contacts with RNAP to DNA beads (right). (**F**) Total number of residue-residue contacts between RNAP and template or non-template strand DNA in the native structure. (**G**) Potential energy values of interactions between RNAP and template or non-template strand DNA. Error bar represents mean *±* standard deviation.

**Supplementary Figure 11.**
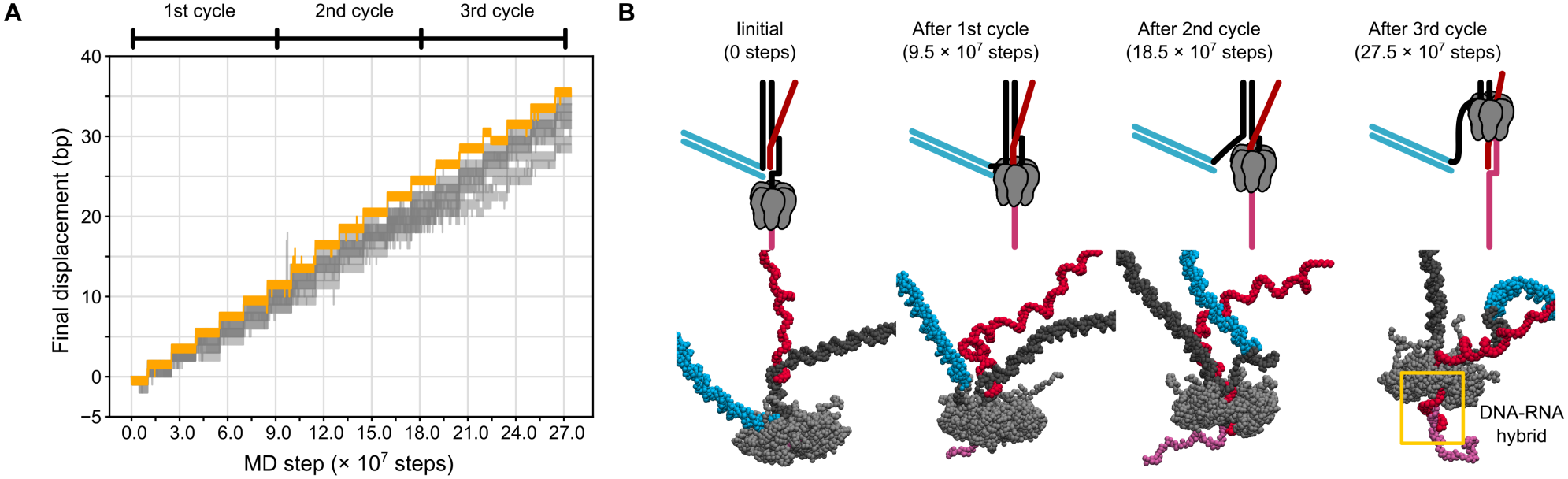
Coarse-grained molecular dynamics simulations of HO- or CD-conflict between gp4 and 100-nt DNA-RNA hybrid. (**A**) Time trajectories of gp4 displacement on HO-conflict with 100-nt RNA under three cycles of potential switching. An orange line indicates one representative trajectory and gray lines indicate all others. (**B**) Schematics (top) and representative structures (bottom) of gp4 and 100-nt RNA with the Y-forked DNA in simulations of HO-conflict.

## Supplementary Movies

***Supplementary Movie 1*. Representative events of HO-conflict between the T7 replisome and T7 RNAP**.

(**A**) Both replisome and RNAP stall. (**B**) Replisome evicts RNAP and stalls. (**C**) Replisome evicts RNAP and passes. (**D**) Replisome pushes RNAP. (**E**) RNAP pushes replisome. Blue and orange open circles point out positions of replisome and RNAP, respectively.

***Supplementary Movie 2*. Representative events of CD-conflict between the T7 replisome and T7 RNAP**.

(**A**) Replisome co-translocates with RNAP. (**B**) Replisome evicts RNAP and passes. (**C**) Replisome bypasses RNAP. (**D**) Both replisome and RNAP stall. (**E**) Replisome evicts RNAP and stalls. Blue and orange open circles point out positions of replisome and RNAP, respectively.

***Supplementary Movie 3*. Representative events of HO-conflict between the T7 replisome and T7 RNAP under a transverse buffer flow**.

(**A**) Replisome stalls and RNAP stalls. (**B**) Replisome pushes RNAP. (**C & D**) Replisome recycles RNAP to the lagging strand in two independent events. Orange open circles point out positions of RNAP on the DNA.

***Supplementary Movie 4*. Representative events of CD-conflict between the T7 replisome and T7 RNAP under a transverse buffer flow**.

(**A**) Replisome stalls and RNAP stalls. (**B**) Replisome co-translocates with RNAP. Orange open circles point out positions of RNAP on the DNA.

***Supplementary Movie 5*. Representative trajectories of ssDNA translocation (A) and dsDNA unwinding (B) of the gp4 helicase**.

***Supplementary Movie 6*. Representative trajectories of HO- (A) and CD-conflict (B) between gp4 and T7 RNAP**.

***Supplementary Movie 7*. Representative trajectories of conflict between gp4 and DNA-RNA hybrid: (A) HO-conflict with 24-nt RNA. (B) CD-conflict with 24-nt RNA. (C) HO-conflict with 100-nt RNA**.

## Supplementary Tables

**Supplementary Table 1.**
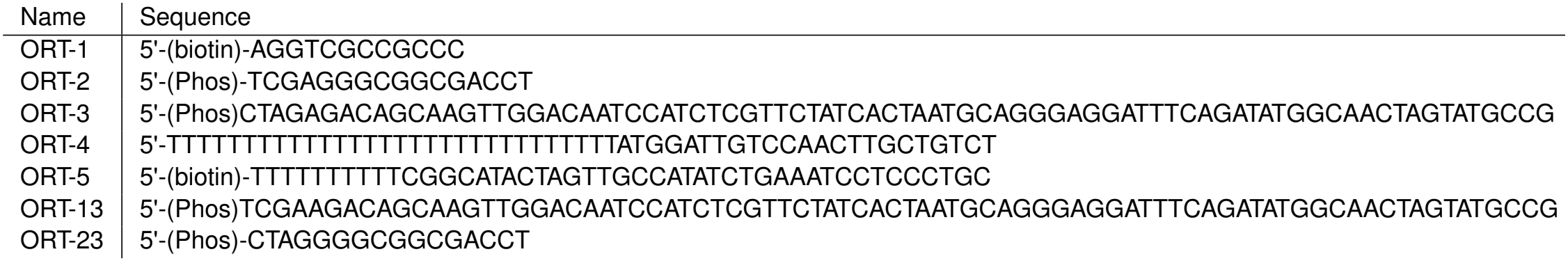
DNA oligos for Y-fork DNA substrate preparation.

## References

Abraham, M. J., Murtola, T., Schulz, R., Páll, S., Smith, J. C., Hess, B., and Lindahl, E. (2015). Gromacs: High performance molecular simulations through multi-level parallelism from laptops to supercomputers. SoftwareX, 1-2:19–25. doi: 10.1016/j.softx.2015.06.001.

Azvolinsky, A., Giresi, P. G., Lieb, J. D., and Zakian, V. A. (2009). Highly Transcribed RNA Polymerase II Genes Are Impediments to Replication Fork Progression in Saccharomyces cerevisiae. Molecular Cell, 34(6):722–734. doi: 10.1016/j.molcel.2009.05.022.

Banerjee, D., Tateishi-Karimata, H., Ohyama, T., Ghosh, S., Endoh, T., Takahashi, S., and Sugimoto, N. (2020). Improved nearest-neighbor parameters for the stability of RNA/DNA hybrids under a physiological condition. Nucleic Acids Research, 48(21):12042–12054. doi: 10.1093/nar/gkaa572.

Bayona-Feliu, A., Herrera-Moyano, E., Badra-Fajardo, N., Galván-Femenía, I., Soler-Oliva, M. E., and Aguilera, A. (2023). The chromatin network helps prevent cancer-associated mutagenesis at transcription-replication conflicts. Nature Communications, 14(1):6890. doi: 10.1038/s41467-023-42653-0.

Bhat, K. P. and Cortez, D. (2018). Rpa and RAD51: fork reversal, fork protection, and genome stability. Nature Structural & Molecular Biology, 25(6):446–453. doi: 10.1038/s41594-018-0075-z.

Boudreau, B. A., Hron, D. R., Qin, L., van der Valk, R. A., Kotlajich, M. V., Dame, R. T., and Landick, R. (2018). Stpa and Hha stimulate pausing by RNA polymerase by promoting DNA–DNA bridging of H-NS filaments. Nucleic Acids Research, 46(11):5525–5546. doi: 10.1093/nar/gky265.

Brewer, B. J. (1988). When polymerases collide: Replication and the transcriptional organization of the E. coli chromosome. Cell, 53(5):679–686. doi: 10.1016/0092-8674(88)90086-4.

Brüning, J.-G. and Marians, K. J. (2021). Bypass of complex co-directional replication-transcription collisions by replisome skipping. Nucleic Acids Research, 49(17):9870–9885. doi: 10.1093/nar/gkab760.

Bruno, F., Coronel-Guisado, C., and González-Aguilera, C. (2024). Collisions of RNA polymerases behind the replication fork promote alternative RNA splicing in newly replicated chromatin. Molecular Cell, 84(2):221–233.e6. doi: 10.1016/j.molcel.2023.11.036.

Bussi, G., Donadio, D., and Parrinello, M. (2007). Canonical sampling through velocity rescaling. The Journal of Chemical Physics, 126(1):014101. doi: 10.1063/1.2408420.

Chong, S., Chen, C., Ge, H., and Xie, X. S. (2014). Mechanism of Transcriptional Bursting in Bacteria. Cell, 158(2):314–326. doi: 10.1016/j.cell.2014.05.038.

Cooke, M. B., Welch, K. T., Deus Ramirez, L., Hagstrom, K. M., Wen, A. X., Halliday, J. A., Rosenberg, S. M., and Herman, C. (2025). Transcription–replication collisions trigger high-fidelity replication reset. Nucleic Acids Research, 53(22):gkaf1227. doi: 10.1093/nar/gkaf1227.

D. Edelstein A., A. Tsuchida M., Amodaj, N., Pinkard, H., D. Vale R., and Stuurman, N. (2014). Advanced methods of microscope control using μManager software. Journal of Biological Methods, 1(2):1. doi: 10.14440/jbm.2014.36.

Darden, T., York, D., and Pedersen, L. (1993). Particle mesh Ewald: An N log(N) method for Ewald sums in large systems. The Journal of Chemical Physics, 98(12):10089–10092. doi: 10.1063/1.464397.

Deshpande, A. M. and Newlon, C. S. (1996). Dna Replication Fork Pause Sites Dependent on Transcription. Science, 272(5264):1030–1033. doi: 10.1126/science.272.5264.1030.

Duderstadt, K. E., Geertsema, H. J., Stratmann, S. A., Punter, C. M., Kulczyk, A. W., Richardson, C. C., and Van Oijen, A. M. (2016). Simultaneous Real-Time Imaging of Leading and Lagging Strand Synthesis Reveals the Coordination Dynamics of Single Replisomes. Molecular Cell, 64(6):1035–1047. doi: 10.1016/j.molcel.2016.10.028.

Dunn, J. J., Studier, F. W., and Gottesman, M. (1983). Complete nucleotide sequence of bacteriophage T7 DNA and the locations of T7 genetic elements. Journal of Molecular Biology, 166(4):477–535. doi: 10.1016/S0022-2836(83)80282-4.

Edelstein, A., Amodaj, N., Hoover, K., Vale, R., and Stuurman, N. (2010). Computer Control of Microscopes Using μManager. Current Protocols in Molecular Biology, 92(1). doi: 10.1002/0471142727.mb1420s92. [Online; accessed 2026-11-01].

Essmann, U., Perera, L., Berkowitz, M. L., Darden, T., Lee, H., and Pedersen, L. G. (1995). A smooth particle mesh Ewald method. The Journal of Chemical Physics, 103(19):8577–8593. doi: 10.1063/1.470117.

Fenstermaker, T. K., Petruk, S., Kovermann, S. K., Brock, H. W., and Mazo, A. (2023). Rna polymerase II associates with active genes during DNA replication. Nature, 620(7973): 426–433. doi: 10.1038/s41586-023-06341-9.

Fernandez, A. J. and Berger, J. M. (2021). Mechanisms of hexameric helicases. Critical Reviews in Biochemistry and Molecular Biology, 56(6):621–639. doi: 10.1080/10409238.2021.1954597.

Fiser, A. and Šali, A. Modeller: Generation and Refinement of Homology-Based Protein Structure Models, volume 374, pages 461–491. Elsevier, (2003). ISBN 978-0-12-182777-9. doi: 10.1016/S0076-6879(03)74020-8. URL https://linkinghub.elsevier.com/retrieve/pii/S0076687903740208. [Online; accessed 2021-12-24].

Fleming, P. J., Correia, J. J., and Fleming, K. G. (2024). The molecular basis for hydrodynamic properties of PEGylated human serum albumin. Biophysical Journal, 123(16): 2379–2391. doi: 10.1016/j.bpj.2024.05.019.

Gao, Y. and Yang, W. (2020). Different mechanisms for translocation by monomeric and hexameric helicases. Current Opinion in Structural Biology, 61:25–32. doi: 10.1016/j.sbi.2019.10.003.

Gao, Y., Cui, Y., Fox, T., Lin, S., Wang, H., De Val, N., Zhou, Z. H., and Yang, W. (2019). Structures and operating principles of the replisome. Science, 363(6429):eaav7003. doi: 10.1126/science.aav7003.

Geertsema, H. J., Kulczyk, A. W., Richardson, C. C., and Van Oijen, A. M. (2014). Single-molecule studies of polymerase dynamics and stoichiometry at the bacteriophage T7 replication machinery. Proceedings of the National Academy of Sciences, 111(11):4073–4078. doi: 10.1073/pnas.1402010111.

Goehring, L., Huang, T. T., and Smith, D. J. (2023). Transcription–Replication Conflicts as a Source of Genome Instability. Annual Review of Genetics, 57(1):157–179. doi: 10.1146/annurev-genet-080320-031523.

Gómez-González, B. and Aguilera, A. (2019). Transcription-mediated replication hindrance: a major driver of genome instability. Genes & Development, 33(15-16):1008–1026. doi: 10.1101/gad.324517.119.

Hamperl, S. and Cimprich, K. A. (2016). Conflict Resolution in the Genome: How Transcription and Replication Make It Work. Cell, 167(6):1455–1467. doi: 10.1016/j.cell.2016.09.053.

Hamperl, S., Bocek, M. J., Saldivar, J. C., Swigut, T., and Cimprich, K. A. (2017). Transcription-Replication Conflict Orientation Modulates R-Loop Levels and Activates Distinct DNA Damage Responses. Cell, 170(4):774–786.e19. doi: 10.1016/j.cell.2017.07.043.

Hantz, E., Larue, V., Ladam, P., Le Moyec, L., Gouyette, C., and Huynh Dinh, T. (2001). Solution conformation of an RNA–DNA hybrid duplex containing a pyrimidine RNA strand and a purine DNA strand. International Journal of Biological Macromolecules, 28(4):273–284. doi: 10.1016/S0141-8130(01)00123-4.

Hao, N., Krishna, S., Ahlgren-Berg, A., Cutts, E. E., Shearwin, K. E., and Dodd, I. B. (2014). Road rules for traffic on DNA—systematic analysis of transcriptional roadblocking in vivo. Nucleic Acids Research, 42(14):8861–8872. doi: 10.1093/nar/gku627.

Hess, B., Bekker, H., Berendsen, H. J. C., and Fraaije, J. G. E. M. (1997). Lincs: A linear constraint solver for molecular simulations. Journal of Computational Chemistry, 18(12):1463–1472. doi: 10.1002/(SICI)1096-987X(199709)18:12<1463:: AID-JCC4>3.0.CO;2-H.

Hill, F. R., Van Oijen, A. M., and Duderstadt, K. E. (2018). Detection of kinetic change points in piece-wise linear single molecule motion. The Journal of Chemical Physics, 148(12): 123317. doi: 10.1063/1.5009387.

Hinckley, D. M., Freeman, G. S., Whitmer, J. K., and de Pablo, J. J. (2013). An experimentallyinformed coarse-grained 3-site-per-nucleotide model of DNA: Structure, thermodynamics, and dynamics of hybridization. The Journal of Chemical Physics, 139(14):144903. doi: 10.1063/1.4822042.

Hori, N. and Takada, S. (2012). Coarse-Grained Structure-Based Model for RNA-Protein Complexes Developed by Fluctuation Matching. Journal of Chemical Theory and Computation, 8(9):3384–3394. doi: 10.1021/ct300361j.

Huang, J., Rauscher, S., Nawrocki, G., Ran, T., Feig, M., De Groot, B. L., Grubmüller, H., and MacKerell, A. D. (2017). Charmm36m: an improved force field for folded and intrinsically disordered proteins. Nature Methods, 14(1):71–73. doi: 10.1038/nmeth.4067.

Huisjes, N. M., Retzer, T. M., Scherr, M. J., Agarwal, R., Rajappa, L., Safaric, B., Minnen, A., and Duderstadt, K. E. (2022). Mars, a molecule archive suite for reproducible analysis and reporting of single-molecule properties from bioimages. eLife, 11:e75899. doi: 10.7554/eLife.75899.

Humphrey, W., Dalke, A., and Schulten, K. (1996). Vmd: Visual molecular dynamics. Journal of Molecular Graphics, 14(1):33–38. doi: 10.1016/0263-7855(96)00018-5.

Jeong, Y.-J., Rajagopal, V., and Patel, S. S. (2013). Switching from single-stranded to double-stranded DNA limits the unwinding processivity of ring-shaped T7 DNA helicase. Nucleic Acids Research, 41(7):4219–4229. doi: 10.1093/nar/gkt133.

Jia, X., Gao, X., Zhang, S., Inman, J. T., Hong, Y., Singh, A., Rashid, F., Berger, J. M., Patel, S. S., and Wang, M. D. (2025). Torsion is a dynamic regulator of DNA replication stalling and reactivation. Nature Communications, 16(1):10543. doi: 10.1038/s41467-025-65567-5.

Kireeva, M. L., Walter, W., Tchernajenko, V., Bondarenko, V., Kashlev, M., and Studitsky, V. M. (2002). Nucleosome Remodeling Induced by RNA Polymerase II. Molecular Cell, 9(3): 541–552. doi: 10.1016/S1097-2765(02)00472-0.

Koh, H. R., Roy, R., Sorokina, M., Tang, G.-Q., Nandakumar, D., Patel, S. S., and Ha, T. (2018). Correlating Transcription Initiation and Conformational Changes by a Single-Subunit RNA Polymerase with Near Base-Pair Resolution. Molecular Cell, 70(4):695–706.e5. doi: 10.1016/j.molcel.2018.04.018.

Kumar, C., Batra, S., Griffith, J. D., and Remus, D. (2021). The interplay of RNA:dna hybrid structure and G-quadruplexes determines the outcome of R-loop-replisome collisions. eLife, 10:e72286. doi: 10.7554/eLife.72286.

Kurat, C. F., Yeeles, J. T., Patel, H., Early, A., and Diffley, J. F. (2017). Chromatin Controls DNA Replication Origin Selection, Lagging-Strand Synthesis, and Replication Fork Rates. Molecular Cell, 65(1):117–130. doi: 10.1016/j.molcel.2016.11.016.

Li, W., Wang, W., and Takada, S. (2014). Energy landscape views for interplays among folding, binding, and allostery of calmodulin domains. Proceedings of the National Academy of Sciences, 111(29):10550–10555. doi: 10.1073/pnas.1402768111.

Liu, B. and Alberts, B. M. (1995). Head-On Collision Between a DNA Replication Apparatus and RNA Polymerase Transcription Complex. Science, 267(5201):1131–1137. doi: 10.1126/science.7855590.

Liu, B., Lie Wong, M., Tinker, R. L., Geiduschek, E. P., and Alberts, B. M. (1993). The DNA replication fork can pass RNA polymerase without displacing the nascent transcript. Nature, 366(6450):33–39. doi: 10.1038/366033a0.

Liu, L. F. and Wang, J. C. (1987). Supercoiling of the DNA template during transcription. Proceedings of the National Academy of Sciences, 84(20):7024–7027. doi: 10.1073/pnas.84.20.7024.

Lu, X.-J. and Olson, W. K. (2008). 3dna: a versatile, integrated software system for the analysis, rebuilding and visualization of three-dimensional nucleic-acid structures. Nature Protocols, 3(7):1213–1227. doi: 10.1038/nprot.2008.104.

Matos, D. A., Zhang, J.-M., Ouyang, J., Nguyen, H. D., Genois, M.-M., and Zou, L. (2020). Atr Protects the Genome against R Loops through a MUS81-Triggered Feedback Loop. Molecular Cell, 77(3):514–527.e4. doi: 10.1016/j.molcel.2019.10.010.

Mazzuoli, M.-V., van Raaphorst, R., Martin, L. S., Bock, F. P., Thierry, A., Marbouty, M., Waclawiková, B., Stinenbosch, J., Koszul, R., and Veening, J.-W. (2025). Hu promotes higher order chromosome organization and influences DNA replication rates in Streptococcus pneumoniae. Nucleic Acids Research, 53(8):gkaf312. doi: 10.1093/nar/gkaf312.

Meng, Y. and Zou, L. (2025). Building an integrated view of R-loops, transcription, and chromatin. DNA Repair, 149:103832. doi: 10.1016/j.dnarep.2025.103832.

Mirkin, E. V. and Mirkin, S. M. (2005). Mechanisms of Transcription-Replication Collisions in Bacteria. Molecular and Cellular Biology, 25(3):888–895. doi: 10.1128/MCB.25.3.888-895.2005.

Murata, Y., Niina, T., and Takada, S. (2025). Opencafemol: A coarse-grained biomolecular simulator on GPU with its application to vesicle fusion. Biophysical Journal. doi: 10.1016/j.bpj.2025.07.012. [Online; accessed 2025-07-29].

Nagae, F., Murata, Y., Yamauchi, M., Takada, S., and Terakawa, T. (2025). Mechanistic models of asymmetric hand-over-hand translocation and nucleosome navigation by CMG helicase. Nature Communications, 16(1):10304. doi: 10.1038/s41467-025-65232-x.

Nagae, F., Endo, S., Murayama, Y., and Terakawa, T. (2026). In vitro reconstitution of chromatin replication recapitulates symmetric histone recycling. Nature Communications, 17 (1):9627. doi: 10.1038/s41467-026-76520-5.

Niina, T., Brandani, G. B., Tan, C., and Takada, S. (2017). Sequence-dependent nucleosome sliding in rotation-coupled and uncoupled modes revealed by molecular simulations. PLOS Computational Biology, 13(12):e1005880. doi: 10.1371/journal.pcbi.1005880.

O’Donnell, M., Langston, L., and Stillman, B. (2013). Principles and Concepts of DNA Replication in Bacteria, Archaea, and Eukarya. Cold Spring Harbor Perspectives in Biology, 5 (7):a010108–a010108. doi: 10.1101/cshperspect.a010108.

Osmundson, J. S., Kumar, J., Yeung, R., and Smith, D. J. (2017). Pif1-family helicases cooperatively suppress widespread replication-fork arrest at tRNA genes. Nature Structural & Molecular Biology, 24(2):162–170. doi: 10.1038/nsmb.3342.

Parrinello, M. and Rahman, A. (1981). Polymorphic transitions in single crystals: A new molecular dynamics method. Journal of Applied Physics, 52(12):7182–7190. doi: 10.1063/1.328693.

Peng, T., Thorn, K., Schroeder, T., Wang, L., Theis, F. J., Marr, C., and Navab, N. (2017). A BaSiC tool for background and shading correction of optical microscopy images. Nature Communications, 8(1):14836. doi: 10.1038/ncomms14836.

Pomerantz, R. T. and O’Donnell, M. (2010). Direct Restart of a Replication Fork Stalled by a Head-On RNA Polymerase. Science, 327(5965):590–592. doi: 10.1126/science.1179595.

Prado, F. and Aguilera, A. (2005). Impairment of replication fork progression mediates RNA polII transcriptionassociated recombination. The EMBO Journal, 24(6):1267–1276. doi: 10.1038/sj.emboj.7600602.

Qian, J., Lubkowska, L., Zhang, S., Tan, C., Hong, Y., Fulbright, R. M., Inman, J. T., Kay, T. M., Jeong, J., Gotte, D., Berger, J. M., Kashlev, M., and Wang, M. D. (2026). Chromatin Buffers Torsional Stress During Transcription. Science, 391(6792):eadv0134. doi: 10.1126/science.adv0134.

Quinet, A., Lemaçon, D., and Vindigni, A. (2017). Replication Fork Reversal: Players and Guardians. Molecular Cell, 68(5):830–833. doi: 10.1016/j.molcel.2017.11.022.

Retzer, T. M., Rajappa, L. T., Takahashi, M., Hamdan, S. M., and Duderstadt, K. E. (2026). Real-time imaging of rotation during synthesis by the replisome. Science Advances, 12: eadx4089.

Roeder, R. G. (2019). 50+ years of eukaryotic transcription: an expanding universe of factors and mechanisms. Nature Structural & Molecular Biology, 26(9):783–791. doi: 10.1038/s41594-019-0287-x.

Rojas, P., Wang, J., Guglielmi, G., Sadurnì, M. M., Pavlou, L., Leung, G. H. D., Rajagopal, V., Spill, F., and Saponaro, M. (2024). Genome-wide identification of replication fork stalling/pausing sites and the interplay between RNA Pol II transcription and DNA replication progression. Genome Biology, 25(1):126. doi: 10.1186/s13059-024-03278-8.

Scherr, M. J., Wahab, S. A., Remus, D., and Duderstadt, K. E. (2022). Mobile origin-licensing factors confer resistance to conflicts with RNA polymerase. Cell Reports, 38(12):110531. doi: 10.1016/j.celrep.2022.110531.

Schindelin, J., Arganda-Carreras, I., Frise, E., Kaynig, V., Longair, M., Pietzsch, T., Preibisch, S., Rueden, C., Saalfeld, S., Schmid, B., Tinevez, J.-Y., White, D. J., Hartenstein, V., Eliceiri, K., Tomancak, P., and Cardona, A. (2012). Fiji: an open-source platform for biological-image analysis. Nature Methods, 9(7):676–682. doi: 10.1038/nmeth. 2019.

Schrödinger, L. and DeLano, W. The PyMOL Molecular Graphics System, Version 2.4. http://www.pymol.org/pymol,(2020). URL http://www.pymol.org/pymol.

Srivatsan, A., Tehranchi, A., MacAlpine, D. M., and Wang, J. D. (2010). Co-Orientation of Replication and Transcription Preserves Genome Integrity. PLoS Genetics, 6(1): e1000810. doi: 10.1371/journal.pgen.1000810.

Stogryn, A. (1971). Equations for Calculating the Dielectric Constant of Saline Water (Correspondence). IEEE Transactions on Microwave Theory and Techniques, 19(8):733–736. doi: 10.1109/TMTT.1971.1127617.

Stoy, H., Zwicky, K., Kuster, D., Lang, K. S., Krietsch, J., Crossley, M. P., Schmid, J. A., Cimprich, K. A., Merrikh, H., and Lopes, M. (2023). Direct visualization of transcriptionreplication conflicts reveals post-replicative DNA:rna hybrids. Nature Structural & Molecular Biology, 30(3):348–359. doi: 10.1038/s41594-023-00928-6.

Studitsky, V. M. (1997). Mechanism of Transcription Through the Nucleosome by Eukaryotic RNA Polymerase. Science, 278(5345):1960–1963. doi: 10.1126/science.278.5345.1960.

Sun, B., Singh, A., Sultana, S., Inman, J. T., Patel, S. S., and Wang, M. D. (2018). Helicase promotes replication re-initiation from an RNA transcript. Nature Communications, 9(1): 2306. doi: 10.1038/s41467-018-04702-x.

Terakawa, T. and Takada, S. (2014). Respac: Method to Determine Partial Charges in Coarse-Grained Protein Model and Its Application to DNA-Binding Proteins. Journal of Chemical Theory and Computation, 10(2):711–721. doi: 10.1021/ct4007162.

Tsirkas, I., Dovrat, D., Thangaraj, M., Brouwer, I., Cohen, A., Paleiov, Z., Meijler, M. M., Lenstra, T., and Aharoni, A. (2022). Transcription-replication coordination revealed in single live cells. Nucleic Acids Research, 50(4):2143–2156. doi: 10.1093/nar/gkac069.

Van Gunsteren, W. F. and Berendsen, H. J. C. (1988). A Leap-frog Algorithm for Stochastic Dynamics. Molecular Simulation, 1(3):173–185. doi: 10.1080/08927028808080941.

Wasserman, M. R., Schauer, G. D., O’Donnell, M. E., and Liu, S. (2019). Replication Fork Activation Is Enabled by a Single-Stranded DNA Gate in CMG Helicase. Cell, 178(3): 600–611.e16. doi: 10.1016/j.cell.2019.06.032.

Yamauchi, M., Murata, Y., Niina, T., and Takada, S. (2026). OPENCAFEMOL With 3spn.2 DNA Model: Gpu Acceleration for LongTime CoarseGrained Chromatin Simulations. Journal of Computational Chemistry, 47(19):e70460. doi: 10.1002/jcc.70460.

Yeeles, J. T. P., Deegan, T. D., Janska, A., Early, A., and Diffley, J. F. X. (2015). Regulated eukaryotic DNA replication origin firing with purified proteins. Nature, 519(7544):431–435. doi: 10.1038/nature14285.

Yin, Y. and Steitz, T. A. (2004). The Structural Mechanism of Translocation and Helicase Activity in T7 RNA Polymerase. Cell, 116(3):393–404. doi: 10.1016/S0092-8674(04)00120-5.

